# Online planning reshapes preparation and initiation in the primate motor circuit

**DOI:** 10.64898/2026.12.10.772946

**Authors:** Mehrdad Kashefi, Jonathan A. Michaels, Armin Panjehpour, Rhonda Kersten, Jörn Diedrichsen, J. Andrew Pruszynski

## Abstract

Fluent behaviour involves preparing future movements while executing the current one. When only the next movement is known, the motor cortex reuses single-movement dynamics, preparing the next movement during the current one in orthogonal dimensions and launching each movement with a shared condition-independent signal. How the brain plans several movements ahead during execution is unclear. We recorded 11,351 units across the motor circuit while monkeys made seven-reach sequences with one to three upcoming targets visible. When the sequence was known one movement ahead, motor and premotor cortex prepared the next reach as they did when reaches were made in isolation. When it was known two movements ahead, premotor and supplementary motor areas and the internal globus pallidus held the next target in time-varying dimensions outside the preparatory subspace while the current reach was being prepared, and passed it gradually into preparation as its turn approached. Outside the primary motor cortex, reaches prepared during execution were launched with a condition-independent signal distinct from that of reaches made in isolation. Planning ahead thus engages circuits beyond the primary motor cortex, both to hold future targets outside the preparatory subspace and to reshape how successive movements are initiated.

## Introduction

Making a cup of tea and performing a gymnastics routine have little in common, yet both depend on linking individual movements into a fluent sequence (Lashley, 1951). A fluent sequence is faster than the same movements made one at a time, because upcoming movements are planned online while the current one is still being made (Ariani *et al*., 2021; Kashefi *et al*., 2024; Diedrichsen *et al*., 2026). Movements in a sequence also shape one another, each being adjusted to suit those that follow, a phenomenon known as coarticulation (Sosnik *et al*., 2004; Ramkumar *et al*., 2016; Kashefi, Diedrichsen and Pruszynski, 2025). Both properties require the motor system to represent future movements while it controls the present one.

For a single reach, preparatory activity brings the motor cortical population to a state suited to the upcoming movement (Churchland *et al*., 2010, 2012), in dimensions that do not activate the muscles (Kaufman *et al*., 2014; Elsayed *et al*., 2016). A large condition-independent signal then occurs, which is thought to trigger the transition from preparation to execution (Kaufman *et al*., 2016; Kashefi *et al*., 2025). Execution then unfolds in a different set of dimensions, so that the preparatory and execution subspaces are orthogonal to each other (Elsayed *et al*., 2016) (**Fig. 1A**). When two reaches are made in rapid succession, the motor cortex reuses these stages such that the second reach is prepared while the first is being executed and is then triggered when its turn for execution comes (Ames, Ryu and Shenoy, 2019; Zimnik and Churchland, 2021). Because the two subspaces are orthogonal, preparing the second reach can occur without disturbing the first reach (**Fig. 1B**).

**Figure 1.**
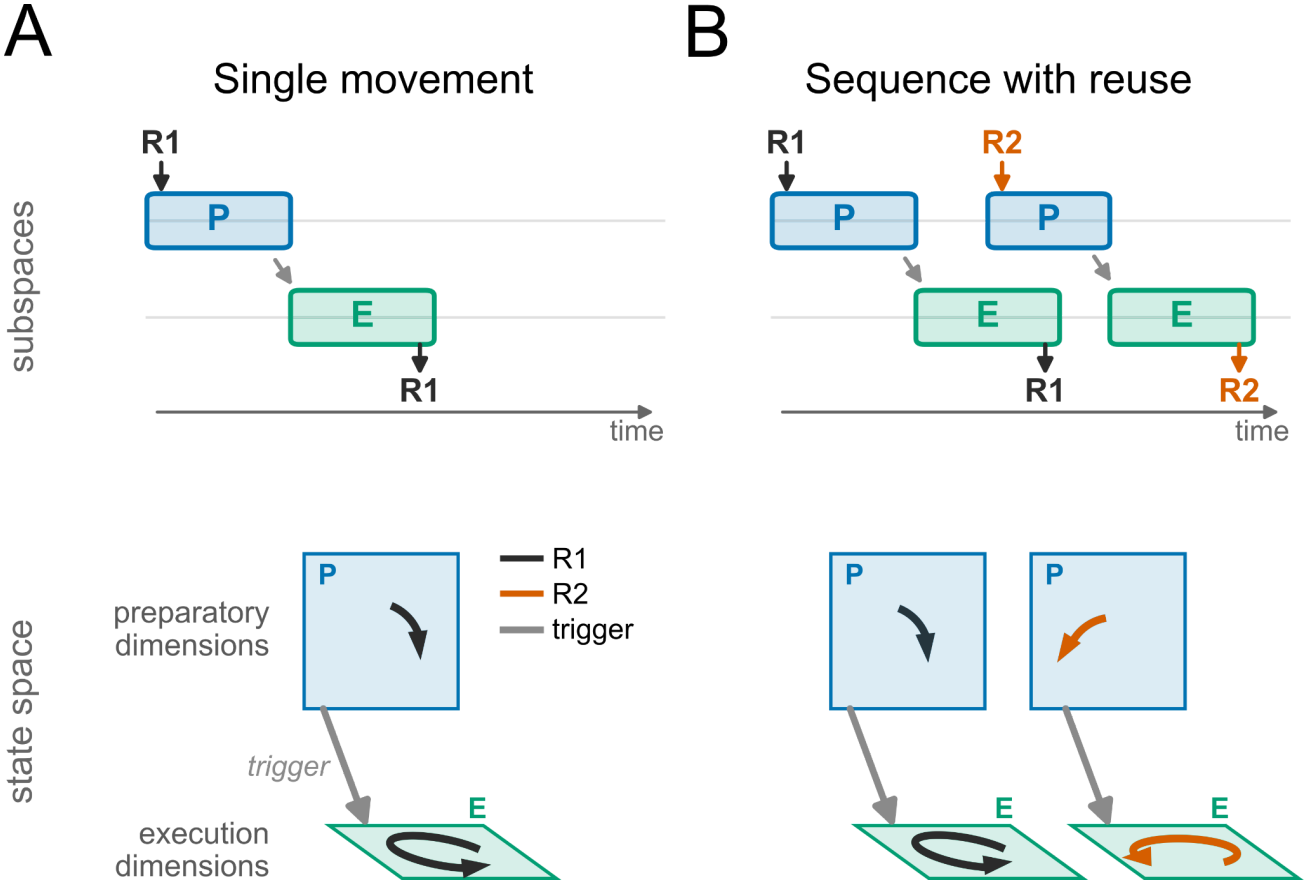
Preparation and execution of single reaches (R1, R2), and their reuse in a sequence. **A**) Single movement. Top: time course of activity in the preparatory (P) and execution (E) subspaces. Bottom: the same in neural state space. Neural population activity moves within the preparatory dimensions to the preparatory state of R1, and the trigger launches a rotational trajectory in the execution dimensions that produces the reach. **B**) A sequence of two reaches that reuses these stages (Zimnik & Churchland 2021). Top: R2 is prepared in P while R1 is executed in E. R2 is then triggered into E once R1 has ended. Bottom: both reaches pass through the same preparatory and execution dimensions in turn (black, R1; orange, R2). Because P and E are orthogonal, R2 can be prepared without disturbing R1.

In principle, this reuse mechanism could produce a sequence of any length, one movement at a time. However, in reaching movements, human behaviour suggests at least two reaches ahead are planned, and this plan changes how the current reach is executed, a form of coarticulation (Kashefi *et al*., 2024; Panjehpour *et al*., 2026). In line with this, single neurons selective for movements several steps ahead or for the order of movements, have long been described in the supplementary motor areas (Tanji and Shima, 1994; Shima and Tanji, 2000), prefrontal cortex (Averbeck *et al*., 2002; Fujii and Graybiel, 2003; Averbeck, Sohn and Lee, 2006; Mushiake *et al*., 2006) and the basal ganglia (Jin, Tecuapetla and Costa, 2014). Critically, it remains unknown how population activity in these regions relates to the reuse mechanism in M1 and PMd, and whether this mechanism holds for longer sequences in which several future movements are known in advance.

To address this gap, we recorded from large neural populations with Neuropixels probes while two rhesus monkeys made sequences of seven reaches. We recorded in M1 and dorsal premotor cortex (PMd), where the reuse mechanism was established (Zimnik and Churchland, 2021), as well as the supplementary and pre-supplementary motor areas (SMA, pre-SMA), prefrontal cortex (PFC) and the internal globus pallidus (GPi), where sequence-related signals are prominent at the single neuron level. We varied the planning horizon, the number of upcoming targets visible at any moment, from one to three. With a horizon of one, the monkey could only see one target at a time such that every reach was prepared from rest after the previous one had ended. With longer horizons, one or two further reaches could be planned in advance. In most sessions, one reach was identical on every trial but was preceded and followed by different reaches, so that signals related to past and future reaches could be separated from those related to the movement itself. We could thus directly compare how the same reach was represented when it was prepared from rest and when it could be planned one or two movements ahead.

## Results

### Task, behaviour, and recording setup

We trained two rhesus monkeys (P and M) to make sequences of seven reaches with their arm in an exoskeleton robot (KINARM; **Fig. 2A**). Targets were drawn from a hexagonal grid of 17 possible locations (**Fig. 2B**). Each reach went to a neighbouring location and never returned to the previous target, so every reach was 3 cm long and no sequence reversed on itself **(Fig. 2B**, red example trajectory). Each target was captured by holding the hand inside it for 300 ms. When a target was captured it disappeared and a new target further along the sequence appeared **(Fig. 2C**). A sequence started when the hand rested on a start target. The first target(s) were then displayed for a variable time after which a go cue was given (see Methods; **Supplementary Video 1**). We controlled how far ahead the monkeys could plan by changing the planning horizon, the number of targets visible at any moment (**Fig. 2C**). With a horizon of one (H1), only the current target was shown, and the next one appeared only after the current one was captured. With horizons of two and three (H2, H3), one or two further targets were also visible, drawn in progressively darker grey. Horizons were randomly interleaved from trial to trial, so the horizon of a trial could not be known until the targets first appeared.

**Figure 2.**
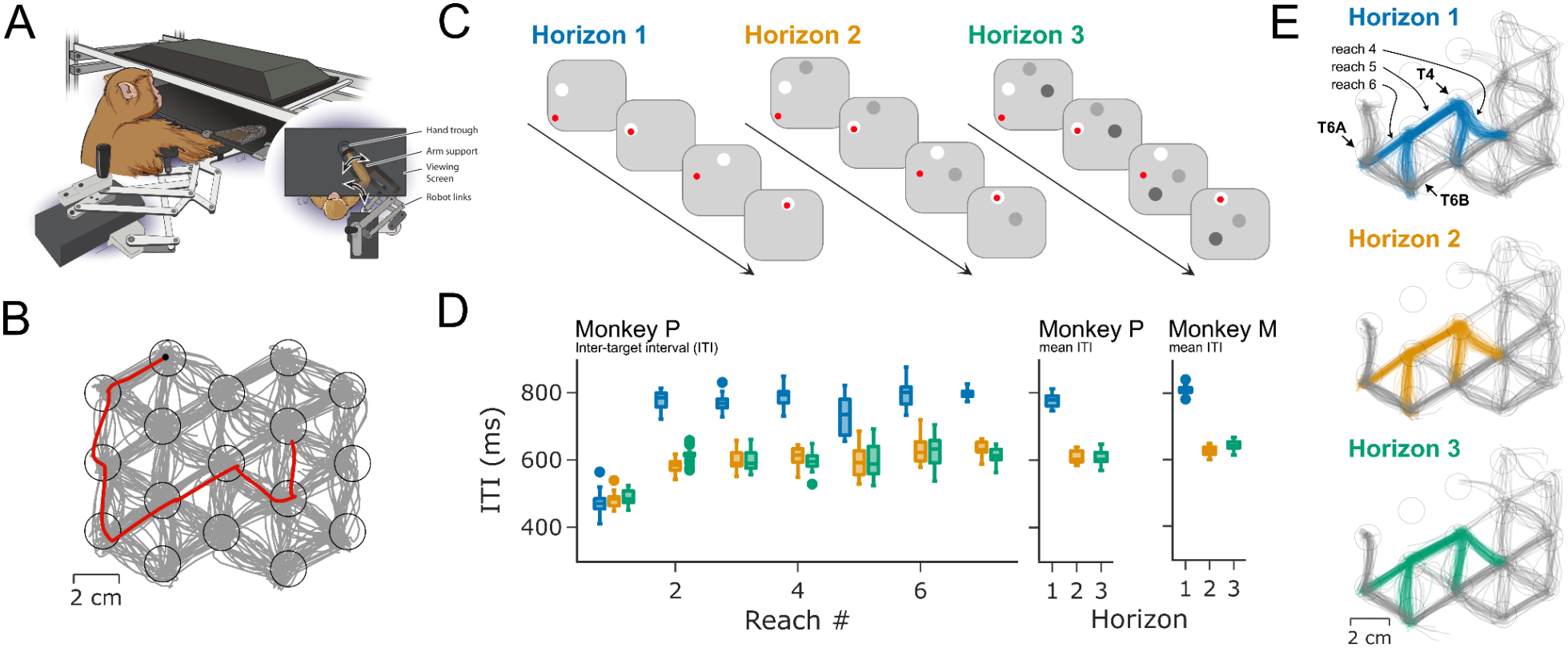
Setup and behaviour. **A)** The monkeys made planar reaches with the arm supported by a KINARM exoskeleton robot. Targets and a hand cursor were shown on a horizontal screen in the plane of the hand, which was hidden from view. **B)** Targets were drawn from a hexagonal grid of 17 locations (circles). Each reach went to a neighbouring location without returning to the previous target, so every reach was 3 cm long and went in one of six directions, five of which were available from any target. Grey: hand paths of every successful trial in one example session (Monkey P). Red: one example sequence of seven reaches with Horizon 1. **C)** Horizon manipulation. Each row shows successive screens of one trial. White: current target. Future targets shown with shades of gray. Red: hand cursor. Each time a target was captured (300 ms hold), the next one in the sequence appeared. Horizon varied randomly from trial to trial. **D)** Inter-target interval (ITI) for each reach and horizon in Monkey P (left; *n* = 22 sessions). For Reach 1, the ITI runs from the go cue to capture of target 1. For later reaches, it runs from one capture to the next and includes the 300 ms hold. Each box summarises session means (centre line, median; dots, outliers). Right: mean ITI over Reaches 2–7 for Monkeys P and M (*n* = 9 sessions). **E)** Segment sequences. In Segment sessions, Reach 5, from T4 to T5, was the same on every trial. T5 is not labelled; it is the target where the two possible Reach 6s begin. Reach 5 was preceded by one of two possible Reach 4s and followed by one of two possible Reach 6s, ending at T6A or T6B. Coloured, hand paths of Reaches 4–6 in each horizon; grey, all other hand paths. Example session from Monkey P.

The horizon strongly affected how fast the monkeys moved through the sequence (**Fig. 2D**). To quantify this observation, we measured the inter-target interval (ITI), the time between consecutive target captures, which includes the 300 ms hold period at each target. Averaged over Reaches 2–7, ITIs fell by about 170–180 ms from H1 to H2 (paired t-tests across sessions; Monkey P: t_(21)_ = 52.1, p < 10^-22^; Monkey M: t_(8)_ = 70.2, p < 10^-11^). Seeing a third target gave no further benefit (Monkey P: t_(21)_ = −0.05, p = 0.96; Monkey M: H3 slightly slower, by 16 ms, t_(8)_ = −9.2, p < 10^-4^). The first reach followed the instructed delay, so it could be fully prepared in every horizon, and its duration, from the go cue to capture of the first target, was similar across horizons (Monkey P: 473–488 ms, all pairwise p > 0.05; Monkey M: 517–533 ms, slightly shorter in H1). In sum, seeing the next target allowed the monkeys to prepare it while the current reach was still in progress, whereas seeing a second target ahead did not speed them up further. This mirrors the horizon effects reported in humans for long dwell times (Kashefi *et al*., 2024).

During initial training and in some recording sessions, sequences were fully random. However, to directly test how the previous and the upcoming reach shape neural activity, we also ran sessions with a partly fixed sequence (**Fig. 2E**; **Supplementary Fig. 1**). In these Segment sessions, Reach 5 was the same on every trial. It was preceded by one of two possible incoming reaches (Reach 4) and followed by one of two possible outgoing reaches (Reach 6). The start location and the remaining reaches (Reaches 1–3 and 7) varied from trial to trial, giving 32–40 distinct sequences per session (see Methods).

We recorded neural activity with Neuropixels probes (see Methods). In both monkeys we recorded from primary motor cortex (M1) and dorsal premotor cortex (PMd), and in Monkey P we also recorded from the supplementary motor area (SMA), pre-SMA, prefrontal cortex (PFC) and the internal globus pallidus (GPi). Across 22 sessions in Monkey P (7 random, 15 Segment) and 9 Segment sessions in Monkey M, we recorded 11,351 single units: 8,806 in Monkey P (M1: 1,424; PMd: 1,686; SMA: 1,033; pre-SMA: 1,450; PFC: 1,461; GPi: 1,752) and 2,545 in Monkey M (M1: 1,801; PMd: 744) (see **Table S1** for session details).

### Planning horizon determines when each area encodes the next target

To quantify how the last reach and preparation of the next one shape neural activity during a reach, we focused on the Segment sequences. In these sequences, for each session, Reach 5 was the same on every trial. It was preceded by one of two Reach 4s and followed by one of two Reach 6s (**Fig. 2E**). We refer to the k-th target of the sequence as Tk, and to its capture, the end of the 300 ms hold on it, as TCk. We aligned neural activity on TC4, after which Reach 5 began. In H1, T5 appeared at TC4, and there was no information about T6 at this moment. In H2, T6 appeared at TC4. The hand paths of Reach 5 were highly similar across horizons and for both possible Reach 6s (**Fig. 3A**). The average paths for the two possible Reach 6s were a median of 0.3–0.6 mm apart, close to the difference between two random halves of the same trials, and separated clearly only after TC5. Speed profiles were nearly the same in H2 and H3, while in H1 Reach 5 started later because T5 appeared only at TC4.

**Figure 3.**
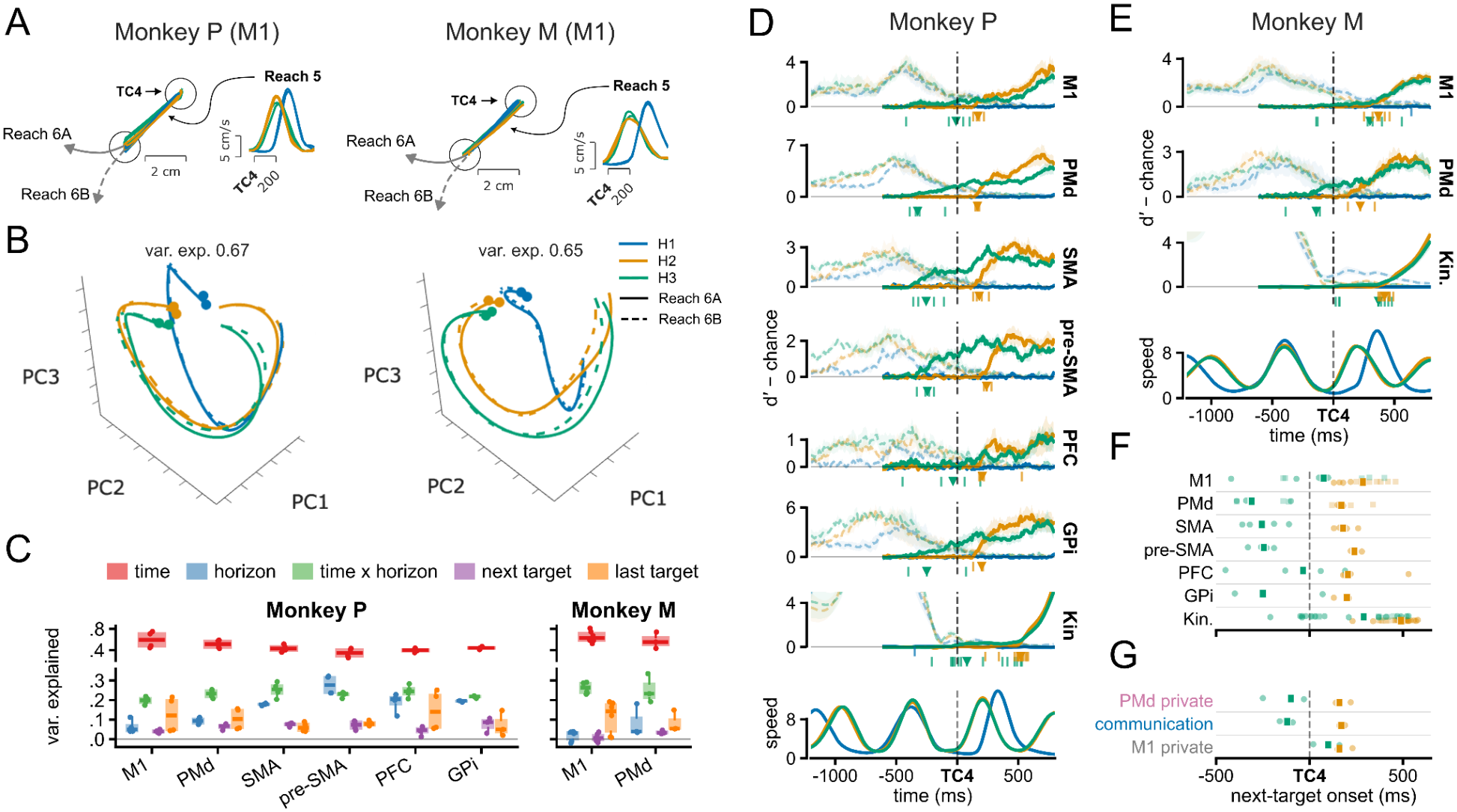
The planning horizon determines when each area encodes the next target. In every panel, colour shows horizon: blue, H1; orange, H2; green, H3. **A)** Hand paths of the common Reach 5, from T4 to T5 (circles), for each horizon in one example session per monkey. Reach 5 was followed by one of two Reach 6s (6A, 6B; grey arrows). Inset: hand speed during Reach 5, aligned on TC4, the capture of T4 (the end of the 300 ms hold on T4). **B)** Top three principal components of trial-averaged M1 activity from −50 to +600 ms around TC4, in the same sessions. Solid and dashed lines show the two possible next reaches (6A, 6B), averaged over the two possible preceding Reaches 4. Dot shows TC4. Values above each plot give the variance explained by the three PCs. **C)** Cross-validated variance decomposition (dPCA marginalization) of activity around TC4, for each area. Each fraction is the share of variance explained by time (condition-independent), horizon, time × horizon, the next target (T6) or the last target (T3). Points are sessions and boxes span their range. For visibility only, the time component is plotted on a separate axis above the other components. Both axes show the same quantity. The last × next interaction was near zero everywhere and is not shown. **D)** Monkey P. Decoding of the next target (T6, solid) and the last target (T3, dashed, faint) over time, aligned on TC4, for each area and for hand position and velocity (Kin). Blue, orange and green traces show H1, H2 and H3. Values are d′ of a cross-validated LDA classifier minus the mean of a label-permutation null (chance), shown as mean ± SEM over sessions. The Kin d′ is clipped at 5, because during Reach 4 the last target is trivially decodable from the hand, whose two possible paths differ in direction. Ticks under each panel show each session’s next-target onset (first significant cluster, cluster-based permutation test, p < 0.05), coloured by horizon, with triangles at the median. Bottom: hand speed (cm/s) for each horizon, mean ± SEM over sessions. The dashed vertical line marks TC4. **E)** Same as D for Monkey M. **F)** Next-target onset by area, in H2 (orange, lower row of each area) and H3 (green, upper row). H1 is not shown because the next target was not decodable in any area. Circles are Monkey P sessions and fainter squares are Monkey M sessions. Bars show the median over the sessions of both monkeys. **G)** Next-target onsets, as in F, for the communication-subspace decomposition of simultaneously recorded PMd and M1 (Monkey P, 3 sessions). The three parts are PMd activity that does not predict M1 (PMd private), PMd activity in the dimensions that predict M1 (communication), and M1 activity not predicted by PMd (M1 private). Colours show horizon as in F. Points are sessions and bars are medians.

Even though Reach 5 was highly similar across conditions, M1 population activity differed across horizons and, more weakly, as a function of planned Reach 6 (**Fig. 3B**). The top three principal components captured 67% of the variance of the trial-averaged activity in Monkey P and 65% in Monkey M. The trajectories were dominated by a large condition-independent activity shared across all conditions and time locked to movement onset. On top of it was a clear horizon effect: the H1 trajectories were displaced relative to H2 and H3. The trajectories for the two next targets separated only slightly, mostly towards the end of Reach 5, and only in H2 and H3, when T6 was visible.

To quantify these components in every area, we used a cross-validated variance decomposition (dPCA marginalization; see Methods). It splits the trial-averaged activity around Reach 5 into parts that depend on time only (condition-independent), on horizon, on the interaction of time and horizon, and on the last (T3) and next (T6) targets (**Fig. 3C**). The decomposition confirmed the PCA picture. In every area, most of the variance was condition-independent. The constant effect of horizon, and its interaction with time, grew from caudal to rostral areas, from 6% in M1 and 9% in PMd to 18–19% in SMA, PFC and GPi and 28% in pre-SMA. The next target (T6) accounted for a small but consistent 4–8% of the variance across areas. The last target (T3) accounted for a comparable or larger share, 6–15%.

Although its share of the variance was small, next-target information could be reliably decoded. To find when each area first represented the next-target, we trained cross-validated linear decoders to classify the two possible Reach 6s at each time point. Onsets were defined with a cluster-based permutation test (**Fig. 3D–E**; see Methods). Information about the last target faded over the course of Reach 5, while information about the next target appeared. In H1 the next target was not decodable in any area within the analysis window, as expected, since T6 had not yet appeared. In H2 the next target became decodable in all areas shortly after it appeared, at about the same time across areas. In Monkey P the median onsets were 165 ms after TC4 in PMd, 170 ms in M1, 180 ms in SMA, 200 ms in GPi, 205 ms in PFC and 240 ms in pre-SMA (**Fig. 3F**). In Monkey M they were 220 ms in PMd and 370 ms in M1. All of these preceded the time at which the next target could be decoded from hand position and velocity (Kin): 520 ms and 420 ms in Monkey P and Monkey M, respectively.

In H3, T6 had been visible for about 600 ms before TC4, and the areas diverged. PMd, SMA, pre-SMA and GPi represented it from about 250–325 ms before TC4, while T6 was still two reaches ahead. M1 and PFC represented it only around TC4 (median −10 and −35 ms), when T6 had become the target of the next reach. Monkey M showed the same order, with onsets of −140 ms in PMd. The early next-target information in H3 is unlikely to reflect differences in movement: Reach 5 was identical for both possible next targets, and the Kinematics decoder (Kin) classified the next target only after TC4, well after the neural onsets **(Fig. 3D–E**). To test this more strictly, we repeated the neural decoding analysis after regressing out of each area all activity linearly predictable from hand position, velocity and acceleration (**Supplementary Fig. 2**; Methods). This removed nearly all next-target information once the reach to T6 began, but the H3 code before TC4 remained largely unchanged.

Because the areas of each monkey were recorded on different days (**Table S1**), onset comparisons across areas should be read with some caution. To test whether this order reflects information passing from PMd to M1, we analysed the subset of Monkey P sessions in which both areas were recorded together, using a low-rank communication subspace approach ((Wu and Pillow, 2025); **Supplementary Fig. 3A–B**). Reduced-rank regression found the dimensions of PMd activity that predict M1 activity (14–28 dimensions, chosen by cross-validation). This splits each area into shared and private parts: PMd activity that does not predict M1 (PMd private), PMd activity projected onto the dimensions that predict M1 (the communication subspace), and M1 activity not predicted by PMd (M1 private). We then decoded the next target from each part (**Fig. 3G**; **Supplementary Fig. 3C–D**). In H2, all parts gained next-target information at about the same time, 160–170 ms after TC4. In H3, next-target information appeared first in PMd, at about the same time in PMd private and in the communication subspace (median −100 and −120 ms). It reached M1 later (+50 ms) and M1 private last (+100 ms). This timing pattern fits a scheme in which, when targets are visible far in advance, information about the reach after next is set up in the premotor cortex and carried into M1 through the communication subspace. Because this is a timing result, it cannot show causal flow: a common input that reaches PMd first and then M1 would produce the same observation.

### Next target is first encoded outside the preparatory subspace

In H2, T6 was encoded during Reach 5, shortly after it appeared at TC4 (**Fig. 3D–E**), as expected if the next reach is prepared alongside the execution of the current one. In H3, however, T6 was encoded well before TC4 in PMd, SMA, pre-SMA and GPi (**Fig. 3F**), while the hand still held T4 and Reach 5 was itself being prepared.

This encoding before TC4 has two interpretations. In the first, H3 recruits a second preparatory subspace (P*), orthogonal to both the preparatory (P) and execution (E) subspaces, so that two future reaches are prepared in parallel and Reach 6 is launched from P* (**Fig. 4A**). In the second, T6 is encoded in dimensions that start orthogonal to P and rotate into it, so that Reach 6 is eventually prepared in P, as it would be in isolation (**Fig. 4B**). To tell these possibilities apart, we therefore need to know the dimensions in which Reach 6 is prepared in isolation, and to ask whether, and when, the T6 code in H2 and H3 enters them. Our design allows us to measure preparation in isolation directly: in H1, T6 appeared only at TC5, after Reach 5 had ended.

**Figure 4.**
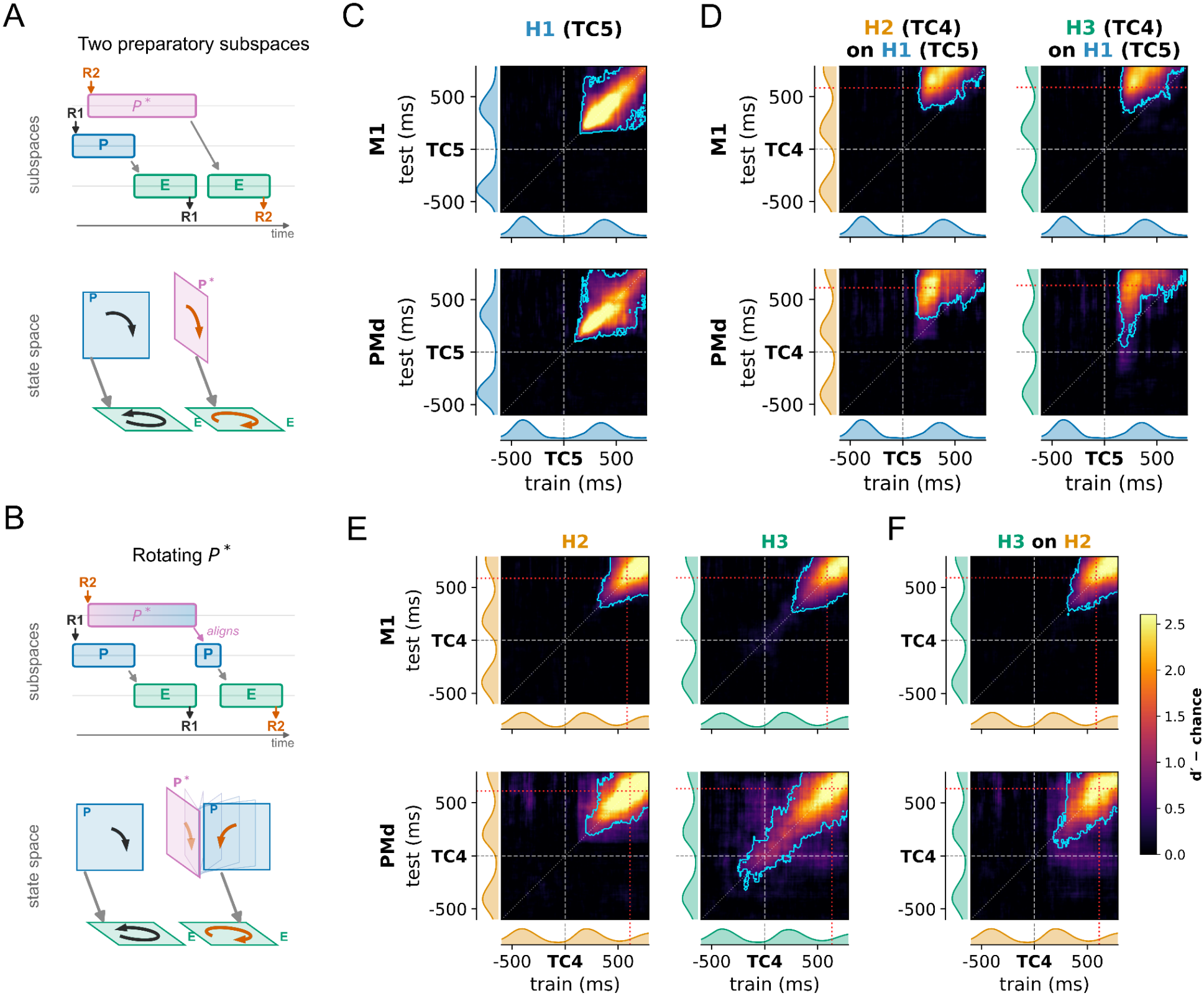
In PMd, T6 is encoded outside the preparatory subspace before TC4 and enters it before Reach 6 (Monkey M). **A)** Two preparatory subspaces. Top, occupancy of the preparatory (P), second preparatory (P*) and execution (E) subspaces over time. R1 is prepared in P and R2 in P*, and each is executed in E. Bottom, the same model in state space. P* is orthogonal to P and to E, and each reach is launched into E by the condition-independent trigger (grey arrows). **B)** Rotating P*. P* starts orthogonal to P and rotates into it during R1 (shaded planes, pink to blue), so that R2 is ultimately prepared in P and launched from P. **C)** Cross-temporal decoding of T6 in H1, aligned on TC5, when T6 appears, in M1 (top) and PMd (bottom). A classifier trained at each time (x axis) was tested at every time (y axis) on held-out trials. Colour, d′ minus the mean of a label-permutation null (axes trained on shuffled labels). Cyan outlines, cells significant (cluster-corrected p < 0.05) in at least half of the sessions. Dashed lines, the alignment event. Dotted diagonal, identity. Marginal traces, mean hand speed of the horizon whose axes (bottom) and data (left) are shown. **D)** H2 (left) and H3 (right) activity, aligned on TC4, tested on the H1 axes from C, aligned on TC5. Left, whether Reach 6 is prepared in H2 in the same dimensions as in isolation. Right, whether, and from when, the H3 code for T6 lies in those dimensions. Red dotted line, mean TC5 in the H2 or H3 data. **E)** Within-horizon cross-temporal decoding in H2 (left) and H3 (right), aligned on TC4. **F)** H3 activity tested on the H2 axes, both aligned on TC4: whether the H3 code for T6 shares the dimensions in which T6 is encoded in H2. In E and F, red dotted lines mark the mean TC5 of the horizon on each axis. C–F share one colour scale. Sessions: M1, n = 6; PMd, n = 3. Monkey P, all areas: Supplementary Figs 4 and 5.

We therefore aligned H1 activity on TC5 and used cross-temporal decoding. A classifier of T6 was trained at each time point and tested at every time point on held-out trials, against a label-permutation null (see Methods). In H1, T6 became decodable shortly after it appeared, around the start of Reach 6, and more strongly as the reach was executed (**Fig. 4C**). We then tested H2 and H3 activity, aligned on TC4, on the axes trained while Reach 6 was prepared and launched in isolation. If H3 prepared Reach 6 in a separate subspace, these axes should not separate H3 activity before Reach 6. Instead, they separated both H2 and H3 activity well before Reach 6 began: in M1 after the hand had entered T5, and in PMd, for H3, already during Reach 5 (**Fig. 4D**). Reach 6 was therefore prepared in the same dimensions as in H1, which rules out a fully separate preparatory subspace. However, the H1 axes never separated H3 activity before TC4, even though PMd already encoded T6 at that time. Before TC4, T6 was therefore encoded outside the preparatory subspace. Monkey P showed the same pattern in M1 and PMd, and also in GPi and, more weakly, SMA (**Supplementary Fig. 4**). Pre-SMA and PFC were the exceptions. Both encoded T6 in all three horizons, yet the H1 axes did not separate H2 or H3 activity before Reach 6 in either area (**Supplementary Fig. 4**). Thus, in these two areas, T6 was encoded in H2 and H3 along different dimensions from those that prepare the same reach in isolation.

We next asked how the encoding of T6 before TC4 evolved (**Fig. 4E**). In PMd, T6 was encoded before TC4 in H3 but not in H2. In H3, the dimensions encoding T6 changed over time: an axis trained before TC4 separated activity only close to its own training time, and axes trained after Reach 5 never separated activity before TC4. To relate this code to the one in H2, we tested H3 activity on the H2 axes (**Fig. 4F**). These axes separated H3 activity at matching times during and after Reach 5, but not before TC4. Monkey P showed the same pattern, with only a weak separation by the H2 axes before TC4 in PMd, SMA and GPi (**Supplementary Fig. 5**).

We further tested whether this observation holds for the random sessions of Monkey P, in which every trial was a unique sequence. Here, we estimated P from activity during the instructed delay before Reach 1 in H1, and an early planning subspace (P*) from H3 activity for the next target just before the current reach began, each on independent trials (see Methods). In H3, the next target was encoded before the current reach began in PMd, SMA, pre-SMA, PFC and GPi. The next target was first encoded in P*, and its variance grew during the current reach. Near the end of the reach, as the encoding in P* declined, it began to rise in P (**Supplementary Fig. 6**).

Together, these results show that in PMd, SMA and GPi the next target is encoded in two stages (**Fig. 4B**). When it is known early, it is first encoded in changing dimensions outside the preparatory subspace while the current reach is prepared and executed. These dimensions align with the preparatory subspace, where the next reach is prepared as it would be in isolation, ready for execution when the current reach ends. M1 encoded the upcoming target only around or after TC4, pre-SMA encoded it early in H3 without entering the preparatory subspace (P), and PFC did neither. Gradual alignment from P* into P also provides a potential route for upcoming goals to bias ongoing preparation, possibly enabling coarticulation.

### Online planning reshapes condition-independent initiation dynamics outside M1

So far we have examined the condition-dependent part of the neural activity, which specifies which reach comes next. In PMd, SMA and GPi, the next target was first encoded in dimensions that changed over time, before entering the subspace that prepares the same reach in isolation. This condition-dependent activity, however, accounted for only a small share of the population variance. The largest share in every area was condition-independent (**Fig. 3C**), and varied systematically with each reach the same way independent of current and future reaches. This signal is thought to trigger each movement. In the reuse account, previously shown in M1 and caudal PMd, this condition-independent signal (CIS) is reused for each reach (Zimnik and Churchland, 2021). Here, we asked whether reaches made in isolation and reaches made within a fluent, online-planned sequence share the same CIS.

To this end, we used the random sessions of Monkey P, in which every reach in the sequence could go in any of six directions. For each reach, we computed the CIS as the principal components of the population activity averaged over the six reach directions. Each reach was aligned on its own start: the go cue for Reach 1, and the end of the hold on the previous target (TC1–TC6) for Reaches 2–7 (see Methods). We first found the two dimensions that captured most of the CIS of one reach in the middle of the sequence, Reach 5 in H1, and projected every reach of every horizon onto them (**Fig. 5A**, PMd). Every reach moved along these dimensions, with a time course locked to its movement, but in H2 and H3 the excursions were smaller. The exception was Reach 1, which followed the instructed delay in every horizon and was nearly identical across horizons. Smaller excursions could reflect a weaker CIS in the same dimensions, or a CIS that lies partly in other dimensions.

**Figure 5.**
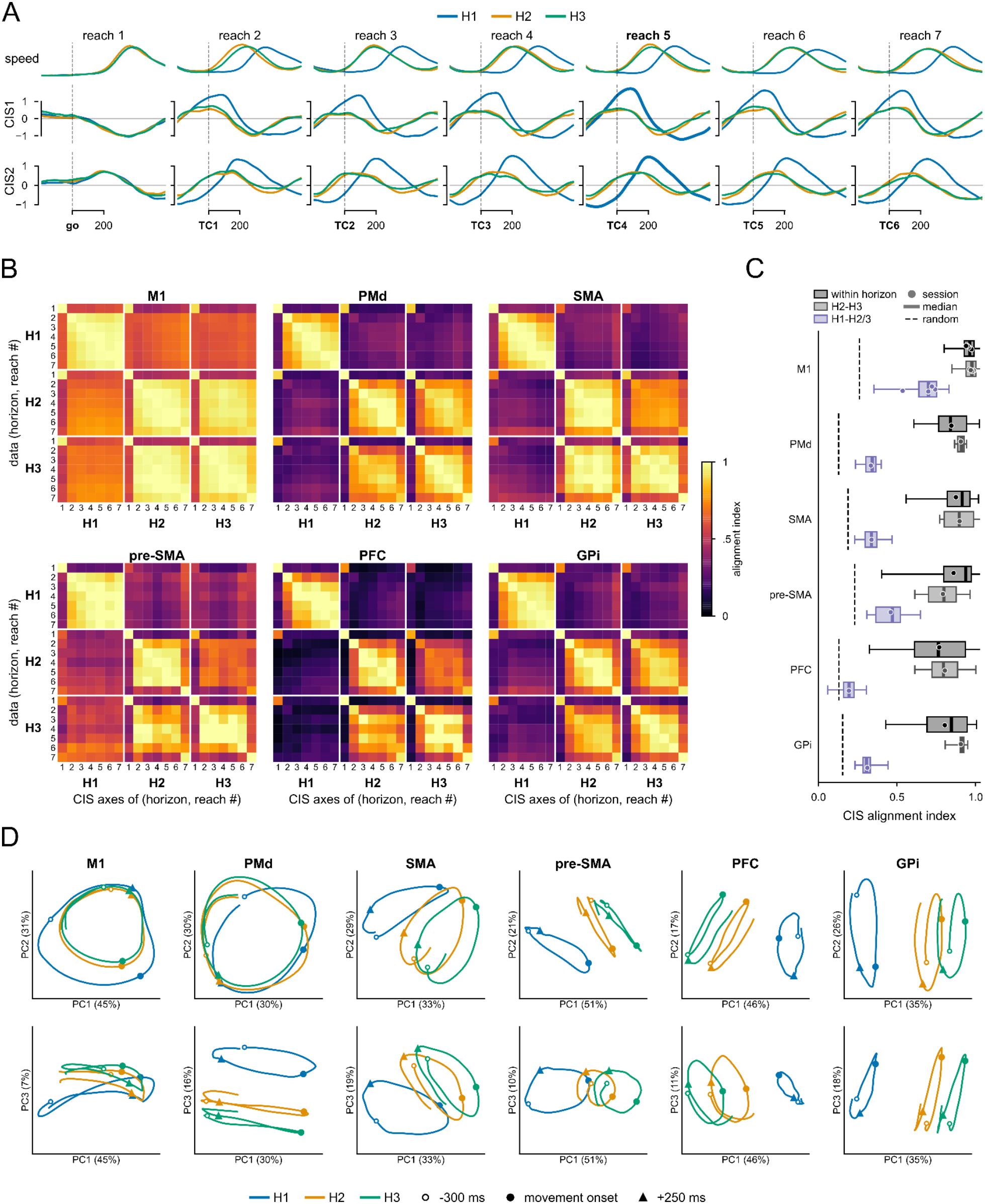
The condition-independent signal differs between reaches made from rest and reaches made within a fluent sequence. All panels show the random sessions of Monkey P. The condition-independent signal (CIS) of a reach is its population activity averaged over the six reach directions. **A)** PMd activity projected onto the two CIS dimensions of Reach 5 in H1, for every reach (columns) and horizon (colours). The reference reach is marked by a bold title and a thicker H1 line. Each reach is aligned on its own start (dashed line): the go cue for Reach 1, and the capture of the previous target (TC1–TC6) for Reaches 2–7. Top row: mean hand speed. The two dimensions are the top principal components of the CIS of Reach 5 in H1, estimated from all its trials. **B)** Pairwise CIS alignment in every area, computed from −200 to +600 ms around the start of each reach. Each matrix holds Reaches 1–7 of H1, H2 and H3 in consecutive blocks. Each cell gives the share of one reach’s CIS variance (row, data) captured by the two CIS dimensions of another reach (column), relative to the share captured by the reach’s own two CIS dimensions. A value of 1 means that the two reaches use the same CIS dimensions. Values are means over sessions. **C)** CIS alignment index by area for Reaches 2–7, pooled by pair type: different reaches within the same horizon (black), the same reach in H2 and H3 (grey), and the same reach in H1 and in H2 or H3 (purple). Boxes show the quartiles over reach pairs pooled over sessions, the line inside each box marks the median, and whiskers show the full range. Dots are session means. The dashed line marks the floor given by covariance-matched random two-dimensional subspaces. **D)** Population state of each horizon, averaged over reach directions and over Reaches 2–7, and aligned on movement onset (−300 to +500 ms). It is projected onto the top three principal components of the three horizons together (top: PC1 against PC2; bottom: PC1 against PC3). Axis labels give the variance explained by each component, and within each area all components are drawn on a common scale. Markers show 300 ms before movement onset (open circle), movement onset (filled circle) and 250 ms after onset (triangle). One session per area is shown (for M1, the session with the most units), and the trajectories are not cross-validated.

To tell these possibilities apart, we compared the CIS dimensions of different reaches with an alignment index. The index is the share of one reach’s CIS variance captured by another reach’s two CIS dimensions, relative to the share captured by its own two dimensions, with dimensions and variance estimated on separate trials (see Methods). An index of 1 means that two reaches use the same CIS dimensions, and covariance-matched random dimensions set the floor. Within each horizon, Reaches 2–7 shared their CIS dimensions (median 0.76–0.96 across areas), and the same reach in H2 and H3 shared them as well (0.80–0.98; **Fig. 5B, C**). Between H1 and H2 or H3, however, the alignment fell to 0.19–0.47 outside M1. This is much closer to the random floor (0.13–0.23) than to the alignment within a horizon. In M1 it fell less, to 0.70 (random floor 0.26). Reach 1, in contrast, was prepared during the instructed delay in every horizon and had largely the same CIS in all three (0.63–0.97 between H1 and H2 or H3; **Fig. 5B**). The difference therefore seemed to depend on how a reach was prepared rather than on the horizon of the trial. The same dissociation held in the Segment sessions of both monkeys, where the CIS was computed over groups of reaches whose directions varied (**Supplementary Fig. 7A, B**).

The alignment index is computed after subtracting each reach’s average activity over time, so it compares the dimensions along which the CIS varies, not the region of the state space through which the population trajectory passes. H1 and H2/H3 could therefore start in different regions of the state space and still be carried by the CIS, along different dimensions, into the same region during the movement. To test this, we examined the population trajectories themselves, averaged over reach directions and over Reaches 2–7. We aligned them on movement onset so that the horizons were compared at matching phases of the movement (**Fig. 5D**). In M1 and PMd, the three horizons traced similar loops in the first two principal components, but the H1 trajectory was displaced from those of H2 and H3 along the third, most clearly in PMd. In SMA, pre-SMA, PFC and GPi, the H1 trajectory occupied its own region of the state space, both before movement onset and during the movement, whereas the H2 and H3 trajectories lay close together. The Segment sessions of both monkeys showed the same arrangement **(Supplementary Fig. 7C**). Outside M1, online-planned reaches (H2 and H3) and reaches made in isolation (H1) therefore evolved through distinct population states throughout initiation and execution, rather than converging onto a common movement-period trajectory from different starting points.

Two control analyses further suggest that the difference in CIS dimensions between H1 and H2/H3 lay in the CIS itself. First, it did not arise from the static dimensions along which H1 was displaced from H2 and H3 (**Fig. 5D**). Subtracting each reach’s time average removes this displacement, but the CIS could still move along the same dimensions over time and so differ between horizons there. Removing these dimensions from the activity altogether left the alignment unchanged (**Supplementary Fig. 8A**). The CIS of H1 and H2/H3 therefore evolved along different directions, rather than differing only in how it moved along the axis that separates the horizons. Second, the difference did not arise from the later movement onset in H1, because aligning every reach on its own movement onset left the alignment essentially unchanged (**Supplementary Fig. 8B**).

Thus, within each horizon the CIS was reused from reach to reach, as the reuse account predicts. However, the CIS that launched reaches within a fluent, online-planned sequence (H2, H3) differed from the one that launched the same reaches from rest (H1), and the population passed through different states on the way to the movement. This difference was largest in premotor, prefrontal and pallidal areas and smallest in M1, where much of the CIS was shared across horizons. So while in PMd, SMA and GPi the next target eventually entered the preparatory subspace used in isolation, the CIS that launches each reach was reorganised when reaches followed one another fluently.

## Discussion

The neural activity that produces a single reach can be divided into three components: condition-dependent preparation, a condition-independent trigger, and execution-related activity in dimensions orthogonal to those of preparation (Churchland *et al*., 2010; Kaufman *et al*., 2014, 2016; Elsayed *et al*., 2016; Kashefi *et al*., 2025). In M1 and caudal PMd, these components are reused when two reaches follow in rapid succession: the second reach is prepared while the first is executed, and each is then triggered in turn (Zimnik and Churchland, 2021). We asked whether this account extends to longer sequences with more than two future targets in view, and how it applies to the broader primate motor circuit including M1 and PMd, as well as SMA, pre-SMA, PFC and GPi. M1 behaved largely as the reuse account predicts at every horizon. With one future target in view (H2), every area encoded the next target only once the current reach was under way. At every horizon, the next reach was eventually prepared in the dimensions that prepare it in isolation, in M1, PMd and GPi and more weakly in SMA, and within each horizon the condition-independent signal was reused from reach to reach. Outside M1, two findings departed from a simple reuse account. First, when a target was known two reaches ahead (H3), PMd, SMA, pre-SMA and GPi held it outside the preparatory dimensions, in a code that changed over time. Second, outside M1, the trigger depended on how a reach was initiated, from rest or within a fluent sequence.

The first departure from a pure reuse account concerns how early a future target was encoded. In the reuse account, a reach is prepared while the previous one is executed, so a future reach overlaps only with the execution of the current reach, and the orthogonality of the preparatory and execution subspaces keeps the two separate. This is precisely what we found in H2: T6 was encoded only once Reach 5 was under way. In H3, by contrast, T6 was encoded from around the time the hand entered T4, before Reach 5 began and while it was itself being prepared. T6 information was held in what we term P*, time-varying dimensions outside the preparatory subspace, which it entered only late in Reach 5. This holding stage overlaps in time with the preparation of the current reach, and so offers a mechanism by which the next reach can shape the current one and lead to coarticulation: while the current reach is prepared, the population activity already carries the next target in P*. Although these dimensions lie outside the preparatory subspace, both codes evolve within the same recurrently connected circuit. Through the dynamics of the circuit, activity that carries next-target information can therefore influence the preparatory dimensions and bias the preparatory state of the current reach, and consequently, how that reach is executed. The gradual alignment of P* towards the preparatory subspace is consistent with such coupling. We found a small trace of such an influence: in H3, but not in H2, T6 could be decoded weakly from the kinematics of Reach 5 (**Fig. 3D–E**), despite the 300 ms hold designed to keep successive reaches apart. Likewise, in humans performing a comparable task, the path of a reach depended on the next target only in H3, when that target was known while the current reach was being prepared (Kashefi *et al*., 2024). The coupling between P* and P can explain how each reach is prepared as it would be in isolation yet neighbouring reaches are coarticulated.

The second departure concerns the condition-independent signal. In M1, much of the condition-independent signal was shared across reaches and horizons. In the other areas, it was misaligned between three kinds of reach: Reach 1, which followed an instructed delay; the H1 reaches, made in reaction to a newly shown target; and the H2 and H3 reaches, which had been prepared during the reach before. This misalignment may be related to how the reaches were initiated: Reach 1 and the H1 reaches were launched by an external cue, whereas in H2 and H3 the hand began to move a median of 44–46 ms after the hold ended, too soon to be a reaction to anything on the screen. Medial premotor areas have been shown to be more engaged by self-initiated and internally guided movements than by visually triggered ones (Mushiake, Inase and Tanji, 1991; Romo and Schultz, 1992) and carry signals for internal timing (Mita *et al*., 2009; Wang *et al*., 2018), whereas M1 passes through the same preparatory events whether a reach is cued or self-initiated (Lara *et al*., 2018). However, this cannot be the whole explanation, because Reach 1 and the H1 reaches, both externally cued, were not perfectly aligned. Nevertheless, our data suggest that, outside M1, the condition-independent signal may have roles beyond triggering the transition from preparation to execution (Kaufman *et al*., 2016).

Both departures set M1 distinctly apart from the other parts of the primate motor circuit. Such a division is what hierarchical sequence models propose. Broadly, hierarchical sequence models propose that a sequence is specified in frontal areas and passed down to the premotor and motor cortex (Lashley, 1951; Rosenbaum, Kenny and Derr, 1983). Our data support only a loose version of this idea. Next-target information did not arrive in rostro-caudal order: in H2 it appeared in all areas within a narrow window, and in H3 it appeared in PFC only around the time it appeared in M1, well after PMd. Instead, the areas differed in how far ahead they represented the sequence: one reach in M1, two in PMd, SMA, pre-SMA and GPi. In simultaneously recorded PMd and M1, T6 was encoded in H3 first in the dimensions of PMd that predict M1 and only later in M1 (**Fig. 3G**). This is consistent with PMd passing it on to M1 once Reach 6 becomes the next reach, although a common input could produce the same order.

The early encoding of the next target that we saw in H3 (P*) resembles how working memory holds several items. In sequence working-memory tasks, prefrontal populations hold each item in its own, nearly orthogonal subspace (Xie *et al*., 2022; Tian *et al*., 2024), bring it into a common subspace once it is selected (Panichello and Buschman, 2021), and rotate encoded memories away from incoming input to avoid interference (Libby and Buschman, 2021). The preparatory and execution subspaces of M1 offer two such slots: one for the reach being executed and one for the reach being prepared. These suffice in H1 and H2, where information about the next reach enters the preparatory subspace while the current reach unfolds in the execution subspace. They also suffice even when the order of the targets has to be remembered: in a continuous-workspace task with identical targets, H2 likewise reused preparatory dimensions across PMd and M1 to encode the next target relative to the current one (Michaels et al., 2026). Only in H3 must a further target be held while the next reach is itself being prepared, and the additional dimensions (P*) then appeared outside M1. Because all targets stayed visible and their order was shown by their brightness, our task placed little demand on holding them in memory, which may be why T6 was encoded more weakly in P* than in the preparatory subspace. We expect P* to play a larger role in tasks that require several items to be held before they are used, such as fully memorised sequences.

Holding several future movements at once is also the central idea of competitive queuing models (Grossberg, 1978; Bullock, 2004) . In these models, all elements of a planned sequence are active in parallel, graded by their order, and the most active element is executed and then suppressed. Such graded activity has been found in monkey prefrontal cortex (Averbeck *et al*., 2002) and in humans (Kornysheva *et al*., 2019), and the weaker encoding of T6 in P* is consistent with it. Our results suggest, however, that strength is not the only way in which upcoming movements are ordered. The reach after next was not simply a weaker copy of the next reach. It was held in different dimensions that changed over time, and entered the dimensions of the next reach only as its turn approached. Indeed, time-varying codes that keep upcoming items apart have also been reported in human speech (Gwilliams *et al*., 2022) and in recent work on online speech decoding from human motor cortex (Krasa *et al*., 2026).

In the current task, the horizon extended to three targets. This followed our human experiments in a similar task, in which most interactions between the elements of a sequence emerged at a horizon of three and seeing further ahead brought no further change in behaviour (Ariani *et al*., 2021; Kashefi *et al*., 2024). How movements further ahead are represented when they are visible remains open, particularly for rapid sequences with shorter hold periods. The 300 ms hold we used was itself chosen to keep successive reaches largely separate, yet humans and monkeys can readily fuse movements into a single smooth action, sometimes with little practice (Kalidindi and Crevecoeur, 2024; Kashefi, Diedrichsen and Pruszynski, 2025; Panjehpour *et al*., 2026; Wright-Wieckowski *et al*., 2026) and more completely after extended training (Sosnik *et al*., 2004; Ramkumar *et al*., 2016). Whether such fusion relies on a representation of the next movement, like P*, that shapes the preparation of the current one, or on a single element (i.e. chunk, (Sakai, Kitaguchi and Hikosaka, 2003; Abrahamse *et al*., 2013; Ramkumar *et al*., 2016)) prepared and triggered as a whole, remains to be tested.

Our task placed minimal demand on working memory, as targets remained on the screen and their order was cued by brightness. Ordinal position accordingly explained little of the population variance, but it could be decoded during the holds between reaches, even after hand kinematics had been regressed out (**Supplementary Fig. 9**): weakly in M1, more strongly in PMd, SMA, pre-SMA and PFC and, perhaps surprisingly, most strongly in GPi. These areas thus carry an abstract representation of position in a sequence even when the task does not require it, in line with ordinal signals reported in medial premotor areas, prefrontal cortex and the basal ganglia (Clower and Alexander, 1998; Shima and Tanji, 2000; Fujii and Graybiel, 2003; Berdyyeva and Olson, 2010; Jin, Tecuapetla and Costa, 2014). We expect this representation to be stronger in tasks that require it explicitly.

More broadly, emerging evidence suggests that the motor circuit builds complex behaviour by reusing the computational building blocks of simpler behaviours and adding those that the new behaviour requires (Amematsro *et al*., 2025; Kashefi *et al*., 2025). Our results suggest that sequence production follows the same logic. When the next target appears only as the current reach begins, the components of single movements are reused: the next reach is prepared while the current one is executed, and is then launched (Zimnik and Churchland, 2021). When more of the sequence is known, a new component holds next target information outside the preparatory subspace while the current reach is prepared, and passes it into that subspace as its turn approaches. M1 stays close to the single-movement account, whereas the other areas, most clearly PMd, SMA and GPi, hold information about future targets and change how each reach is initiated. Because the holding stage overlaps with the preparation of the current reach, it lets the upcoming movement shape the ongoing one. Repeated from reach to reach, this overlap between the holding and preparation stages may explain how long sequences become smooth and coarticulated.

## Methods

### Subjects

Two male rhesus macaques (*Macaca mulatta*) took part in this study: Monkey M (16 years old, 10 kg) and Monkey P (11 years old, 16 kg). The same animals were used in our previous work (Kashefi *et al*., 2025; Michaels *et al*., 2025). All procedures were approved by the Institutional Animal Care and Use Committee at Western University (Protocol #2022-028).

### Apparatus

The monkeys performed the task with the right arm in a KINARM exoskeleton robot (Scott, 1999). The robot supported the weight of the arm and allowed shoulder and elbow movements in the horizontal plane. Targets and a circular cursor (0.5 cm in diameter) showing the position of the index fingertip were displayed on a horizontal screen that blocked direct vision of the arm (**Fig. 2A**). Hand position and velocity were recorded at 1 kHz.

### Task

The monkeys made sequences of seven reaches between targets on a hexagonal grid of 17 locations, each target a circle of 0.7 cm radius (**Fig. 2B**). Each reach went to a neighbouring location, so every reach was 3 cm long and pointed in one of six directions (±30°, ±90° or ±150°). No reach returned to the previous target location. A trial began with a start target, whose location changed from trial to trial. After the monkey had held its hand in the start target for 500 ms, the first targets of the sequence appeared, and the hand had to stay in the start target for an instructed delay. The delay was drawn uniformly between 300 and 800 ms. The go cue was then given by extinguishing the start target and playing an auditory tone. Each target was captured by holding the hand inside it for 300 ms, and the sequence advanced by one target only at the end of this hold. We refer to the k-th target of the sequence as Tk, to the reach to it as Reach k, and to its capture as TCk. The monkey received a small juice reward after each capture and a large one at TC7. The next trial began 2–3 s after TC7. A trial was aborted if the hand left a target before its hold period was complete (i.e. before it was captured), or the next target was not reached within a three second time limit. Aborted trial types were repeated later in the session. Only successful trials were analysed; they made up 74–85% of attempted trials per session in Monkey P and 75–82% in Monkey M.

We controlled how far ahead the monkeys could plan through the planning horizon, the number of targets visible at any moment (**Fig. 2C**). With a horizon of h, the current target and the next h -1 targets of the sequence were shown. The current target was white, and upcoming targets were grey, darker the further ahead they were. With a horizon of one (H1), the next target appeared only at the end of the hold on the current one. With horizons of two and three (H2, H3), one or two upcoming targets were always visible, and at the end of each hold the next target became current and a new target appeared at the far end of the horizon. The first h targets were shown during the instructed delay, so Reach 1 could be prepared in every horizon. Toward the end of the sequence, fewer targets remained to be shown, and during the hold on T7 no upcoming target was visible in any horizon. Horizons were randomly interleaved from trial to trial.

We ran two kinds of sessions. In random sessions (Monkey P only, 7 sessions), every trial type was a different random sequence, with its own start location, presented in one horizon. A session contained 241–300 trial types, a third in each horizon, presented in random order, which gave 212–295 successful trials per session. In Segment sessions (Monkey P, 15 sessions; Monkey M, 9 sessions), every sequence contained the same Reach 5, from T4 to T5. Reach 4 and Reach 6 each took one of two directions, so T3 and T6 each had two possible locations. The two were crossed, and each of the four combinations made up a quarter of the trials. The start location (9–14 locations per session) and Reaches 1–3 and 7 varied across sequences. Each session’s 120 trial types therefore comprised 32–40 different sequences, each presented in all three horizons. The list of trial types was presented in random order and repeated, so that each trial type was typically completed two to four times per session. Each Segment session used one of five segments, labelled B, C, E, F and H (**Fig. 2E; Supplementary Fig. 1; Table S1**). Segment C used the same targets as segment E in reverse order. Monkey P performed all five segments, and Monkey M performed segments C, E, F and H. In total, we analysed 5,791 successful trials in Monkey P (22 sessions) and 4,584 in Monkey M (9 sessions) (**Table S1**).

### Neural recording

Surgical and recording procedures were as in our previous work (Kashefi *et al*., 2025; Michaels *et al*., 2025). Each monkey was implanted with a custom 3D-printed titanium head cap with an integrated recording chamber and head post. The cap was designed from a micro-CT scan to fit the skull. To plan recordings, we registered the CT images to a high-resolution structural MRI acquired before surgery. We then warped atlas segmentations of cortical (CHARM;(Jung *et al*., 2021)) and subcortical (SARM;(Hartig *et al*., 2020)) areas to each monkey’s MRI, which let us plan probe trajectories relative to the implant. In Monkey M, post-mortem validation confirmed that planned trajectories reached their cortical targets within 0.5 mm. Monkey M had a large craniotomy over all recording sites, whereas in Monkey P five 2.7 mm burr holes were drilled at the planned entry points. We recorded with Neuropixels 1.0 NHP Long probes (45 mm; (Trautmann *et al*., 2023)) in Monkey P and Neuropixels 1.0 NHP in Monkey M. Each probe was mounted in a custom holder with a 9 mm (Monkey P) or 2–4 mm (Monkey M) retractable guide tube. For each session, a 3D-printed adapter (Form 3B+, Formlabs; Grey Resin V4) attached the holder to the chamber and aligned the probe with its planned trajectory. In Monkey M, the adapter (BioMed Clear Resin) had an extension that rested on an unused part of the craniotomy for mechanical stability.

We recorded from primary motor cortex (M1) and dorsal premotor cortex (PMd) in both monkeys. In Monkey P, we also recorded from the supplementary motor area (SMA), pre-SMA, prefrontal cortex (PFC; Brodmann area 46) and the internal segment of the globus pallidus (GPi). Each area was recorded with its own probe. In Monkey P, M1 and PMd were recorded simultaneously with two probes, as were SMA and pre-SMA. PFC and GPi were each recorded alone, as was M1 in three random sessions. In Monkey M, one area was recorded per session (M1, 6 sessions; PMd, 3 sessions). M1 recordings targeted both sulcal and gyral M1, and Monkey P’s M1 and PMd recordings were more rostral than Monkey M’s.

### Neural data preprocessing

Neural signals were acquired with SpikeGLX and processed with a custom pipeline (https://github.com/mehrdadkashefi/pixelpipe) built on SpikeInterface (Buccino *et al*., 2020). The preprocessing applied a high-pass filter at 400 Hz, removed noisy channels, corrected the small sampling phase shifts between channels and applied a common average reference. Spikes were then sorted with Kilosort 4 (Pachitariu *et al*., 2024), using its built-in drift correction. Probe drift was small in Monkey P (< 20 µm on average), so we used only Kilosort’s built-in drift correction. In Monkey M, drift was larger (20–100 µm) because of its larger craniotomy. We therefore first estimated the motion with MEDiCINe (Watters, Buccino and Jazayeri, 2025) and corrected the recordings for it by interpolation, then sorted them with Kilosort’s own drift correction turned off. We analysed every unit that Kilosort labelled “good” with its default parameters: 8,806 units in Monkey P and 2,545 in Monkey M (**Table S1**). For the analyses of the condition-independent signal and of ordinal position, we also required units to fire stably throughout the session. Each session was divided into ten equal parts, and a unit was kept only if its mean firing rate was at least 0.05 spikes/s in every part and the standard deviation of these ten means was below 30% of their mean.

Firing rates were estimated at 1 ms resolution by convolving each spike train with a Gaussian kernel. For decoding of target identity, the variance decomposition, the communication subspace and the preparatory-subspace (P) and (P*) analyses, we used a causal half-Gaussian kernel (SD 50 ms), so that the rate at each moment depended only on earlier spikes. For population trajectories, the condition-independent signal and ordinal-position decoding, we used a centred Gaussian kernel (SD 25 ms). For analyses of population geometry, each unit’s rate was soft-normalized by dividing it by its range plus 5 spikes/s, so that units with high firing rates did not dominate (Churchland *et al*., 2012). Activity was aligned to one of three events. The first was the go cue. The second was TCk, the capture of Tk at the end of its 300 ms hold, which is also when the sequence advanced by one target. The third was the movement onset of each reach: the last time before the reach’s peak speed at which hand speed was below 20% of that peak.

### Behavioural analysis

We measured the pace of the sequences with the inter-target interval (ITI), the time between the captures of consecutive targets. The ITI of Reach k (k = 2–7) ran from TC(k−1) to TCk. It therefore contained the time taken to start and complete Reach k as well as the 300 ms hold on Tk. The ITI of Reach 1 ran from the go cue to the moment the hand entered T1, and so contained no hold. Because it began and ended at different events from the other reaches, Reach 1 was compared between horizons only on its own. For each session, we averaged the ITI over successful trials separately for each reach and horizon, and these session means were the unit of analysis. We compared horizons with a repeated-measures ANOVA with reach (2–7) and horizon (H1–H3) as within-session factors, using Greenhouse–Geisser-corrected p values. To summarise each horizon, we also averaged the ITI over Reaches 2–7. We compared horizons on this average with a one-way repeated-measures ANOVA, followed by paired t-tests between horizons with Holm correction, and ran the same pairwise tests within each reach, including Reach 1. Statistics were computed with the Pingouin package for Python (Vallat, 2018).

We detected the movement onset of each reach from hand speed, further smoothed with a Gaussian kernel (SD 10 ms). Movement onset was the last time before the peak at which speed was below 20% of the peak, searching back as far as the peak of the previous reach (for Reach 1, back to the go cue). When speed never fell this low because two reaches blended into one another, onset was set to the speed minimum between their peaks.

### Principal component analysis

To visualise population activity in the repeated segment (**Fig. 3B**), we used the trials of the Segment sessions that contained the segment. Activity was aligned on TC4 and taken from 50 ms before to 600 ms after TC4 in 10 ms steps. The segment had a 2 x 2 x 3 design, with two locations of T3, two locations of T6 and three horizons. To focus on the next target (T6) and the horizon, we averaged over T3, which left six condition means for each session and area. Each unit was soft-normalised by subtracting its mean and dividing by its range plus 5 spikes/s, both taken over the six conditions and all time points. We then applied principal component analysis to the condition means, concatenated over conditions and time, and projected every condition onto the first three components. The variance explained by each component is given in Fig. 3B.

### Variance decomposition

To quantify how much of the population variance in the repeated segment reflected time, horizon and the surrounding targets (**Fig. 3C**), we used the marginalisation procedure of demixed principal component analysis (dPCA; (Kobak *et al*., 2016)). Trials, alignment and window were those of the next-target decoding (below): Segment trials aligned on TC4, from 600 ms before to 800 ms after TC4 in 10 ms bins. The conditions formed the 2 × 2 × 3 design of T3, T6 and horizon described above, with time (140 bins) as a fourth factor.

The trial-averaged activity could therefore be split exactly into 15 orthogonal marginalisations, one for each combination of these factors, whose variances sum to the total. Each unit’s rate was soft normalized similar to the PCA analysis above; the marginalisation itself removes the mean. We grouped the marginalisations into time (the condition-independent part), horizon and time × horizon. We also formed a next-target group (T6 and all its interactions with time and horizon), a last-target group (T3, likewise) and a group for the interaction of T3 and T6 (likewise). The target groups included their interactions with horizon because T6 became visible at different times in different horizons, so most of its variance depended on horizon.

Averaging a limited number of trials per condition leaves noise in every marginalisation, and this noise inflates the small, condition-dependent groups most. We therefore estimated the variance of each marginalisation by cross-validation. The trials of each condition were divided at random into two halves of equal size, leaving out one trial when the number was odd. Each half was averaged and marginalised separately, and the variance of a marginalisation was the inner product of its two half estimates rather than the squared norm of one. Signal common to the two halves contributes to this product, whereas noise, being independent between them, averages to zero. We averaged over 100 random splits and expressed the variance of each group as a fraction of the summed cross-validated variance of all marginalisations, an estimate of the noise-free total.

### Next-target decoding and onset detection

We asked when the next target, T6, became decodable during the repeated segment (**Fig. 3D–F**). For each session, area and horizon, activity was aligned on TC4 and analysed from 600 ms before to 800 ms after TC4 in 10 ms steps. Rates were smoothed with the causal half-Gaussian kernel, so that the rate at each time point depended only on earlier spikes and smoothing could not make information appear early; they were not otherwise normalised. At each time point, a linear discriminant analysis (LDA) classifier was trained to discriminate the two T6 locations. It was tested on held-out trials, with stratified three-fold cross-validation repeated three times. We used the least-squares solver with a fixed shrinkage of 0.3 rather than a shrinkage estimated at each time point (Ledoit and Wolf, 2004), so that the amount of regularisation did not change over time with the strength of the signal. Decodability was the d’ of the held-out trials projected onto the classifier axis. This is the absolute difference between the two class means divided by their pooled within-class standard deviation, multiplied by Hedges’ small-sample correction (Hedges, 1981). Values were averaged over folds and repetitions.

To estimate chance, we repeated the cross-validation 100 times with the target labels permuted across trials. Each trial kept its own time course, so this null preserved the temporal autocorrelation introduced by smoothing. Chance was the mean of the null, and figures show d’ minus chance. Onsets were determined with a cluster-based permutation test (Maris and Oostenveld, 2007), because with 140 time points a single crossing of a fixed threshold would occur by chance in most sessions. At each time point, the threshold was the 95th percentile of the null at that time point, because the null was not constant across the window. Consecutive time points above the threshold formed a cluster, whose mass was the summed excess of d’ over the threshold. Each permutation was thresholded in the same way and contributed its largest cluster mass. An observed cluster was significant when fewer than 5% of permutations produced a cluster at least as large (p < 0.05), and the onset was the first time point of the earliest significant cluster.

In the repeated segment, the hand was in the same place and made the same Reach 5 whichever T6 came next. Its path into T5 could nevertheless bend toward T6 (coarticulation). We therefore applied the same decoder, cross-validation, null and onset test to hand position and velocity (x and y components, four features, each z-scored over trials and time); we refer to this as the kinematic decoder (Kin). T3, the last target, was decoded in the same way, from 1,200 ms before to 800 ms after TC4 (**Fig. 3D–E**).

### Low-rank communication analysis

We asked whether the next target information reached M1 through the dimensions of PMd that predict M1. To do so, we fitted a low-rank model of the relationship between simultaneously recorded PMd and M1 activity (Monkey P, 3 sessions; (Semedo *et al*., 2019; Wu and Pillow, 2025)). Trials, alignment, window and smoothing were those of the next-target decoding. Each unit was soft-normalised by subtracting its mean and dividing by its range plus 5 spikes/s, both taken over all trials, time bins and horizons. The time bins of all trials and horizons were pooled as samples. We predicted M1 activity Y from PMd activity X with ridge reduced-rank regression (Wu and Pillow, 2025). The full-rank ridge solution is Ŵ = (XᵀX + λI)^-1^X^T^Y. Its rank-*k* version is W_k_ = ŴV_k_V_k_^T^, where V_k_ contains the top *k* right singular vectors of the fitted values XŴ. The orthogonal complement of this subspace, PMd’s private subspace, holds PMd activity that does not predict M1.

The ridge penalty and the rank were chosen by five-fold cross-validation, with all time bins of a trial in the same fold, and prediction quality was measured as the variance-weighted R² of held-out M1 activity. We first chose λ from 0, 100, 500, 1,000 and 10,000 as the value that gave the best prediction with the full-rank ridge model. At this λ, we computed the held-out R² for every rank from 1 to 40. We chose the smallest rank whose mean R² across folds was within one standard error of the best (Semedo *et al*., 2019), which gave 14–28 dimensions across sessions. The regression never used the target labels, so fitting it on all trials did not bias the subsequent decoding. We then decoded the next target from four components: first, PMd activity projected onto an orthonormal basis of the communication subspace; second, PMd activity projected onto the *k* highest-variance dimensions of the private subspace, so that it had the same dimensionality as the communication subspace; third, all M1 activity; fourth, M1’s private activity, the part not predicted by PMd, that is Y − XW_k_.

### Cross-temporal generalisation

To test whether the dimensions that carried T6 changed over time and between horizons, we used cross-temporal decoding (King and Dehaene, 2014; Xie *et al*., 2022). The LDA classifier, smoothing and time grid were those of the next-target decoding (10 ms steps from 600 ms before to 800 ms after the alignment event). We used stratified three-fold cross-validation, repeated five times with different random assignments of trials to folds. In each fold, a classifier was trained at each time point on two thirds of the trials of a data set (one horizon of one area in one session) and applied to the remaining third at every time point. This gave a map of d′ for every combination of training and testing time, averaged over folds and repetitions. To capture how Reach 6 was prepared in isolation, H1 data were aligned on TC5, when T6 appeared in H1; H2 and H3 data were aligned on TC4. In cross-horizon maps, classifiers trained on one data set were tested on held-out trials of another. H2 and H3 data were tested on classifiers trained on H1 data (aligned on TC5), and H3 data on classifiers trained on H2 data (both aligned on TC4).

To find regions of significant generalisation, we built a null distribution by retraining all classifiers 100 times with the training labels permuted within each data set, while scoring the held-out trials with their true labels. This null asks whether a classifier trained on the data separates the test trials better than a classifier trained on noise. Permuting the test labels as well would have made the test too lenient late in the window, where the two classes differed so much that almost any axis separated them. Cells above the 95th percentile of their own null were grouped into clusters of adjacent cells (cells sharing an edge), and each cluster’s mass was its summed excess over threshold. Clusters were tested against the largest cluster mass of each permutation, with p computed as for the onsets (p < 0.05); this is the two-dimensional version of the onset test. Maps in the figures show d′ minus the mean of the null, averaged over sessions. Outlines mark cells that belonged to a significant cluster in at least half of an area’s sessions.

### P and P* in the random sessions

We tested whether, in sequences that were never repeated, the next reach was first held in a separate subspace (P*) before entering the subspace that prepares a reach in isolation (P). For this, we used the random sessions of Monkey P (M1, 4 sessions; other areas, 1 session each; **Supplementary Fig. 6**). Each of Reaches 2–6 served in turn as the current reach, Reach k, running from T(k−1) to Tk, and Reach k+1 was the next reach. Activity was aligned on TC(k−1), the start of the current reach, and analysed from 700 ms before to 800 ms after it in 10 ms bins, with rates smoothed by the causal half-Gaussian kernel. Each unit was soft-normalised with a single mean and range (plus 5 spikes/s) taken over all horizons, so that all horizons and the instructed delay shared one space. In H3, T(k+1) appeared at TC(k−2), about 600 ms before TC(k−1); in H2 it appeared at TC(k−1), and in H1 only at TCk.

The next-reach encoding was estimated at each time bin with a linear encoding model. The activity of each unit on each trial and reach was regressed on an intercept and on one-hot indicators of the start and end locations of the current reach (17 locations each), the directions of the previous and current reaches (six each) and the direction of the next reach (six, from Tk to T(k+1)).

The next-reach code was the set of six next-direction coefficients, each expressed relative to their mean (deviation coding), giving one population pattern per direction and time bin. The other regressors kept the code from reflecting where the hand was and which reach it was making. P* was the five-dimensional subspace that captured the most variance of the H3 next-reach code in the 300 ms before TC(k−1). It was found by singular value decomposition of the code concatenated over directions and time bins. P was found in the same way from the code for the direction of Reach 1 in H1, from 200 ms before to 100 ms after the go cue, when T1 was known and the hand was still at the start position; this regression included the start position as a linear covariate. P and P* were thus each the dominant dimensions of one direction code, estimated independently and without any constraint on their relative orientation. As a reference, we drew 20 random five-dimensional subspaces from the covariance of H1 activity (Elsayed *et al*., 2016). The variance of the next-reach code (**Supplementary Fig. 6**) within a subspace Q at time t was ⟨X_(t)_^1^Q, X_(t)_^2^Q⟩, the inner product of two estimates of the code projected onto Q, each fitted on an independent set of trials. Noise is independent between the two estimates and cancels in expectation. No subspace was estimated from trials used to estimate the code it was compared with, and values were averaged over 50 random splits of the trials.

### Condition-independent signal and its alignment

In centre-out tasks, the condition-independent signal (CIS) of a reach is the part of its population response that is common to all reach directions (Kaufman *et al*., 2016). We computed it in the random sessions of Monkey P (**Fig. 5**), where every reach could go in any of six directions. Each reach was aligned on its own start, the go cue for Reach 1 and TC(k−1) for Reach k (k = 2–7), and analysed from 200 ms before to 600 ms after it. Each unit’s rate was divided by its range plus 5 spikes/s, the range taken over the condition means of all reaches and horizons of the session. Within each session and area, for Reach k in horizon h, labelled i = (k, h), let rᵢ(d, t) be the vector of normalised rates of the N units at time t, averaged over the trials of horizon h in which Reach k went in direction d. The CIS of Reach k in horizon h was the equal-weight mean of these condition means over directions, each centred on its mean over time:

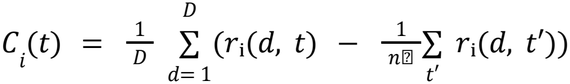

where the outer sum runs over the D directions d (usually all six) and the inner sum over the n□ = 80 time points t′ of this window, one every 10 ms. Stacking Cᵢ(t) over the n□ time points gives the n□ × N matrix Cᵢ. The two CIS dimensions of i, the N × 2 matrix Qᵢ, were the top two principal axes of Cᵢ. For Fig. 5A, the CIS dimensions of Reach 5 in H1 were estimated from all of its trials, and the CIS of every reach and horizon was projected onto them.

To compare the CIS dimensions of two reaches, we defined an alignment index. For two reaches i = (k, h) and j = (k′, h′):

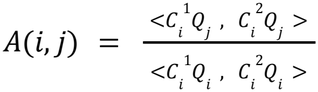

Here Cᵢ¹ and Cᵢ² are two estimates of Cᵢ from independent sets of trials, and ⟨X, Y⟩ = tr(XᵀY) for any two matrices X and Y. The numerator is therefore the cross-validated variance of the CIS of i within the dimensions of j, and the denominator the same within the dimensions of i itself. An index of 1 means that the dimensions of j capture as much of the CIS of i as its own dimensions do, whatever the relative amplitudes of the two signals.

The trials of each horizon were divided, once for all seven reaches, into one half, from which the CIS dimensions were estimated, and two quarters, from which the two CIS estimates were computed. Dimensions and test data therefore never came from the same trials. Only directions with at least one trial in each part were used. This process was repeated for 20 random splits of trials, and the numerator and denominator of the alignment index were each averaged over the 20 splits before their ratio was taken. As a floor, we used 20 random two-dimensional subspaces drawn from the covariance of all condition means of the area (Elsayed *et al*., 2016). For Fig. 5C, pairs among Reaches 2–7 were grouped into three types: different reaches in the same horizon, the same reach in H2 and H3, and the same reach in H1 and in H2 or H3.

In the Segment sessions (**Supplementary Fig. 7**), Reaches 4–6 had only one or two directions, so the CIS of a single reach would have contained its direction-specific response. We therefore grouped the seven reaches into Reach 1, Reaches 2–3, Reaches 4–6 and Reach 7, and estimated the CIS of each group in each horizon from all of its reaches together, as the mean over all of their reach-and-direction conditions. The CIS of Reaches 4–6, for example, pooled the conditions of Reaches 4, 5 and 6. Each group’s CIS dimensions were estimated in the same way from its own reaches, and alignment indices between groups were computed as above. Population states were computed as for Fig. 5D (**Supplementary Fig. 7C**).

To test whether a constant offset between horizons could explain the results, we also removed the static horizon dimensions before computing the alignment (**Supplementary Fig. 8A**). These were the dimensions spanned by each horizon’s time-averaged deviation from the mean over horizons, pooled over Reaches 2–7 (at most two dimensions with three horizons). Within each split, they were estimated from the same half of the trials as the CIS dimensions. For Fig. 5D, the population state of each horizon was its activity aligned on movement onset and averaged over directions and over Reaches 2–7. The states of the three horizons were projected onto the top three principal components of all three together; these trajectories were not cross-validated. We also repeated the analysis with each reach aligned on its own movement onset, from 300 ms before to 500 ms after it (**Supplementary Fig. 8B**).

### Decoding ordinal position

To test whether population activity carried the ordinal position of a movement in the sequence, we decoded position in the random sessions of Monkey P (**Supplementary Fig. 9**), in which no position had a fixed target location or reach direction. We focused on the 300 ms hold on each target Tk, from the moment the hand entered it to TCk (from 300 ms before TCk to TCk), when the hand was still and no new target appeared, because the sequence advanced only at TCk. Each trial therefore gave seven observations, the holds on T1–T7. For each observation, the rate of each unit was averaged in five 60 ms bins, giving five features per unit. Decoding was performed separately for each session, area and horizon.

Because the hand was not in exactly the same state at every position, we removed the part of the neural activity that could be predicted from the kinematics of the same window. Within each training fold, each neural feature was regressed on an intercept and all kinematic features of the window: hand position (x, y), velocity (x, y) and speed in each of the five bins, 25 features z-scored with the training data. The fitted part, computed with the coefficients estimated on the training data, was subtracted from both the training and the test data. Any position information that remained could thus not be predicted linearly from the hand kinematics at any lag within the window. The neural features were then z-scored with the means and standard deviations of the training data. They were classified with an LDA using the least-squares solver and Ledoit–Wolf shrinkage (Ledoit and Wolf, 2004), with five-fold cross-validation (all seven holds of a trial in the same fold) repeated five times.

We report the overall accuracy (chance 1/7) and the accuracy for each position, the diagonal of the row-normalised confusion matrix. To test the overall accuracy against chance, we repeated the decoding 50 times with the position labels shuffled among the seven holds of each trial, each time with one repetition of the cross-validation. This kept the trial structure but broke any consistent code for position. As a reference, the same decoder was applied to the kinematic features alone (Kin).

## Acknowledgments

This work was supported by a CIHR Project Grant to JD and JAP (PJT-175010) as well as funding from the Azrieli Foundation to JAP (via the Collaboration on Motor Planning, Execution and Resilience). MK was supported by an Ontario Graduate Scholarship. JAM was supported by a Banting Postdoctoral Fellowship, a Vector Institute Postgraduate Affiliation, and a BrainsCAN Postdoctoral Fellowship (Canada First Research Excellence Fund). JAP received a salary award from the Canada Research Chairs Program.

## Author contributions

Conceptualization: MK, JAP, JD

Data collection: MK, JAM, RK, AP

Analysis and visualization: MK

Supervision: JD, JAP

Writing – original draft: MK

Writing– review and editing: MK, JAM, AP, JD, JAP

## Code and data availability

Neural data analysis and visualization were performed using a custom toolbox (https://github.com/mehrdadkashefi/latent_analysis). Data and code are available from the corresponding author upon request.

## Supplementary

**Table 1.** List of recording sessions.

| **Monkey** | **Name** | **Type** | **Areas** | **Good units** | **Trials** |
|---|---|---|---|---|---|
| P | 2024-07-17 | random | M1 | M1 161 | 295 |
| P | 2024-07-18 | random | M1 | M1 240 | 291 |
| P | 2024-07-19 | random | M1 | M1 118 | 212 |
| P | 2024-07-22 | Segment E | M1, PMd | M1 221, PMd 401 | 255 |
| P | 2024-07-23 | Segment C | M1, PMd | M1 83, PMd 265 | 356 |
| P | 2024-07-24 | Segment E | M1, PMd | M1 222, PMd 345 | 341 |
| P | 2024-07-25 | Segment C | M1, PMd | M1 182, PMd 276 | 313 |
| P | 2024-07-26 | random | SMA, pre-SMA | SMA 229, pre-SMA 165 | 236 |
| P | 2024-07-29 | Segment H | SMA, pre-SMA | SMA 245, pre-SMA 417 | 281 |
| P | 2024-07-30 | Segment F | SMA, pre-SMA | SMA 211, pre-SMA 284 | 270 |
| P | 2024-07-31 | Segment H | SMA, pre-SMA | SMA 146, pre-SMA 348 | 235 |
| P | 2024-08-01 | Segment F | SMA, pre-SMA | SMA 202, pre-SMA 236 | 246 |
| P | 2024-08-05 | Segment C | GPi | GPi 188 | 263 |
| P | 2024-08-06 | Segment G | GPi | GPi 506 | 80 |
| P | 2024-08-07 | random | PFC | PFC 351 | 260 |
| P | 2024-08-08 | Segment B | PFC | PFC 136 | 250 |
| P | 2024-08-09 | Segment E | PFC | PFC 473 | 210 |
| P | 2024-08-14 | random | GPi | GPi 449 | 217 |
| P | 2024-08-15 | Segment E | GPi | GPi 609 | 327 |
| P | 2024-08-19 | Segment B | PFC | PFC 260 | 323 |
| P | 2024-08-20 | Segment E | PFC | PFC 241 | 292 |
| P | 2024-08-21 | random | M1, PMd | M1 197, PMd 399 | 238 |
| **P** | **22 sessions** | **7 random, 15 set** |  | **8,806** | **5,791** |
| M | 2024-04-05 | Segment C | M1 | M1 382 | 460 |
| M | 2024-04-11 | Segment F | PMd | PMd 165 | 501 |
| M | 2024-04-12 | Segment C | M1 | M1 177 | 514 |
| M | 2024-04-17 | Segment E | M1 | M1 364 | 504 |
| M | 2024-04-19 | Segment C | M1 | M1 301 | 593 |
| M | 2024-04-22 | Segment H | PMd | PMd 306 | 545 |
| M | 2024-04-23 | Segment E | M1 | M1 264 | 502 |
| M | 2024-04-24 | Segment F | PMd | PMd 273 | 485 |
| M | 2024-04-25 | Segment C | M1 | M1 313 | 480 |
| **M** | **9 sessions** | **9 set** |  | **2,545** | **4,584** |

**Supplementary Figure 1.**
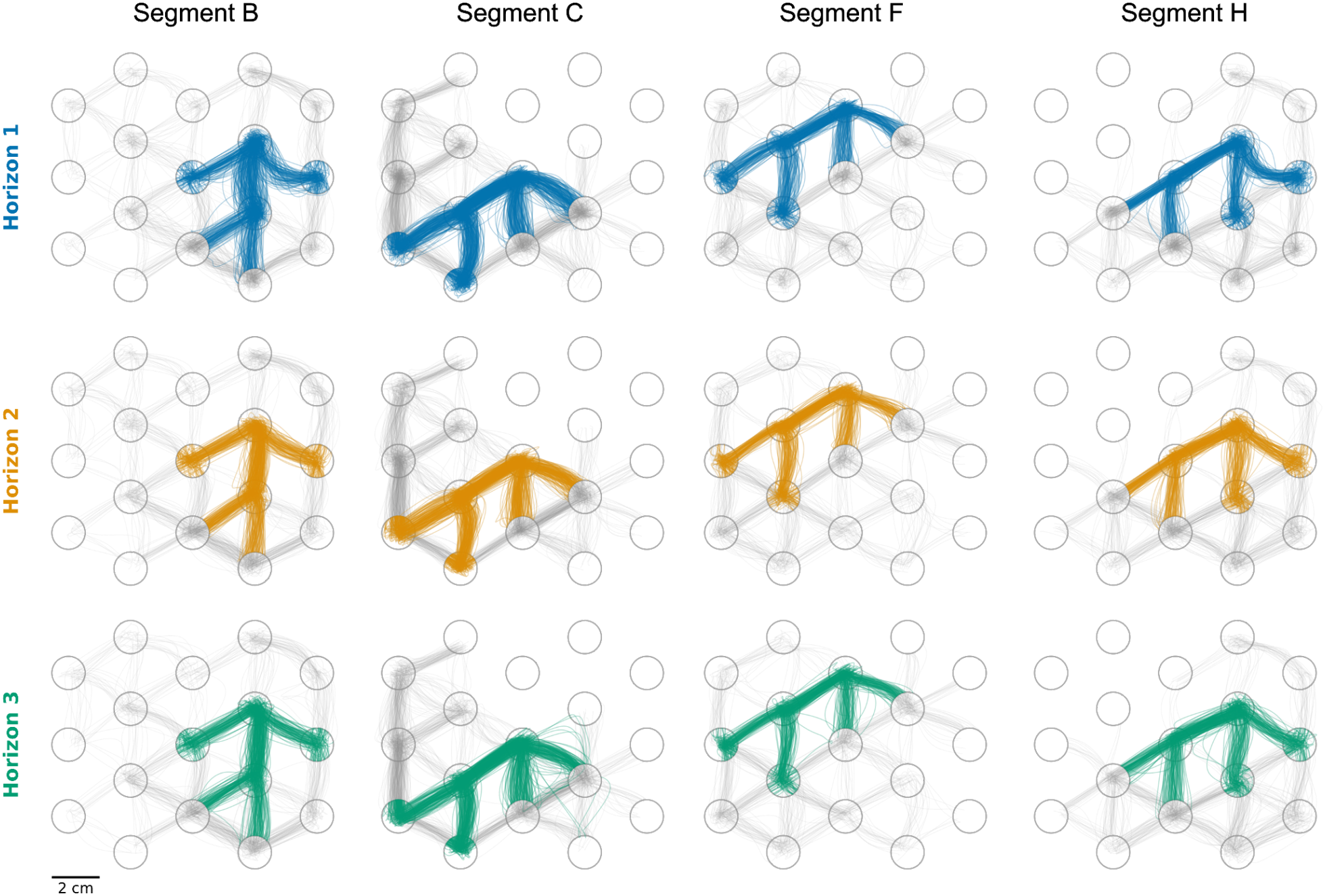
Hand paths in the Segment sessions of Monkey P. Each column shows one repeated segment and each row one horizon (H1–H3). Together with segment E (Fig. 2E), these are the five segments used in the 15 Segment sessions of Monkey P. Within a segment, reach 5 was the same on every trial. It was preceded by one of two reaches 4 and followed by one of two reaches 6, and each of the four combinations made up about a quarter of the trials. Coloured lines show reaches 4–6 of every trial. Grey lines show reaches 1–3 and 7 of the same trials; these reaches and the start location changed from trial to trial. Circles mark the 17 target locations (0.7 cm). Paths are pooled over all successful trials of the sessions that used each segment (B: 2 sessions, 573 trials; C: 3 sessions, 932 trials; F: 2 sessions, 516 trials; H: 2 sessions, 516 trials), split about equally across horizons. Segment C visits the same targets as segment E in reverse order. Monkey M performed segments C, E, F and H (4, 2, 2 and 1 sessions; not shown). Scale bar, 2 cm.

**Supplementary Figure 2.**
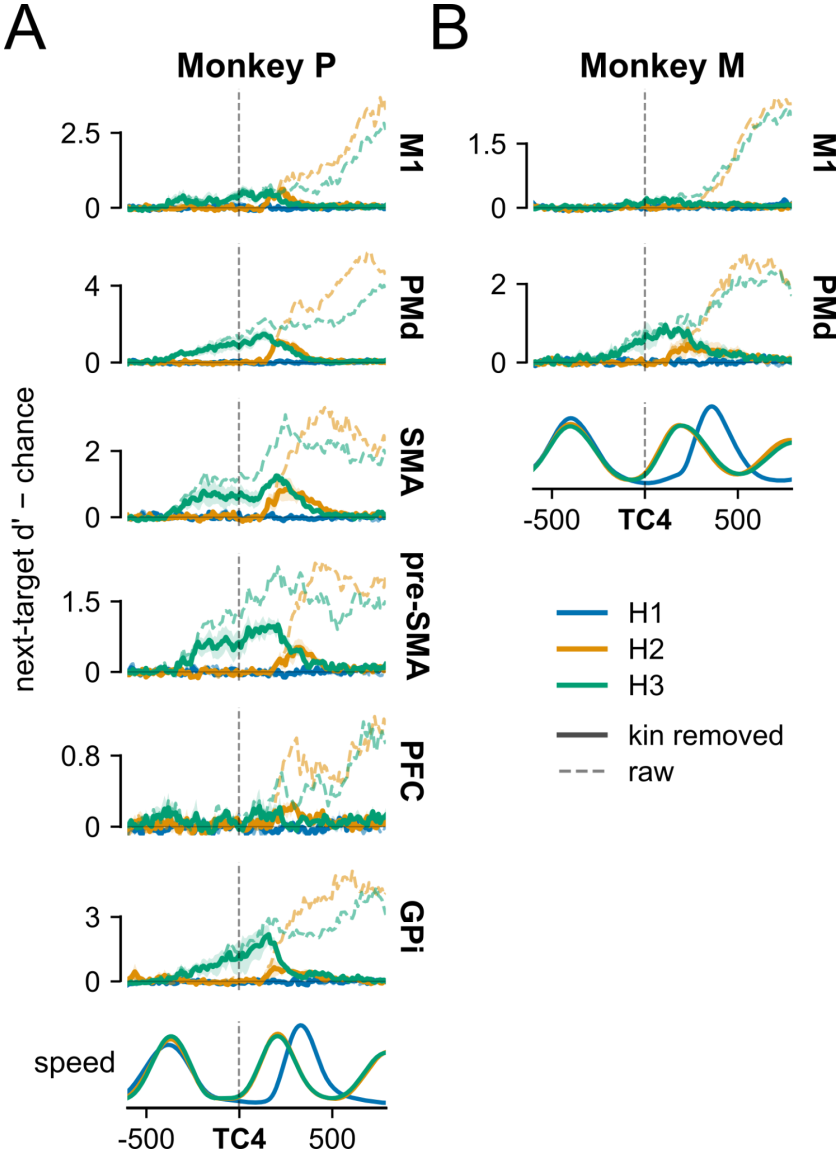
Next-target decoding after removing Kinematics from the neural data. Time course of decoding the identity of target 6 from population activity in each area, shown as d′ − chance for (A) Monkey P and (B) Monkey M. Time is aligned to TC4, the end of the 300 ms hold on target 4, which is when the reach to target 5 starts. Dashed lines show decoding from the raw firing rates, as in Figure 3. Solid lines show decoding from the same activity after all neural variance linearly predictable from Kinematics was regressed out. At each time bin, the Kinematics regressors were hand position, velocity and acceleration from 100 ms before to 300 ms after that bin, in 50 ms steps. These 54 features were reduced to the principal components that explain 95% of their variance (about 9 components). The regression was fitted within each cross-validation fold on the training trials only, without the target labels. Lines show the mean over sessions, with shading for ±SEM on the Kinematics-removed traces.

**Supplementary Figure 3.**
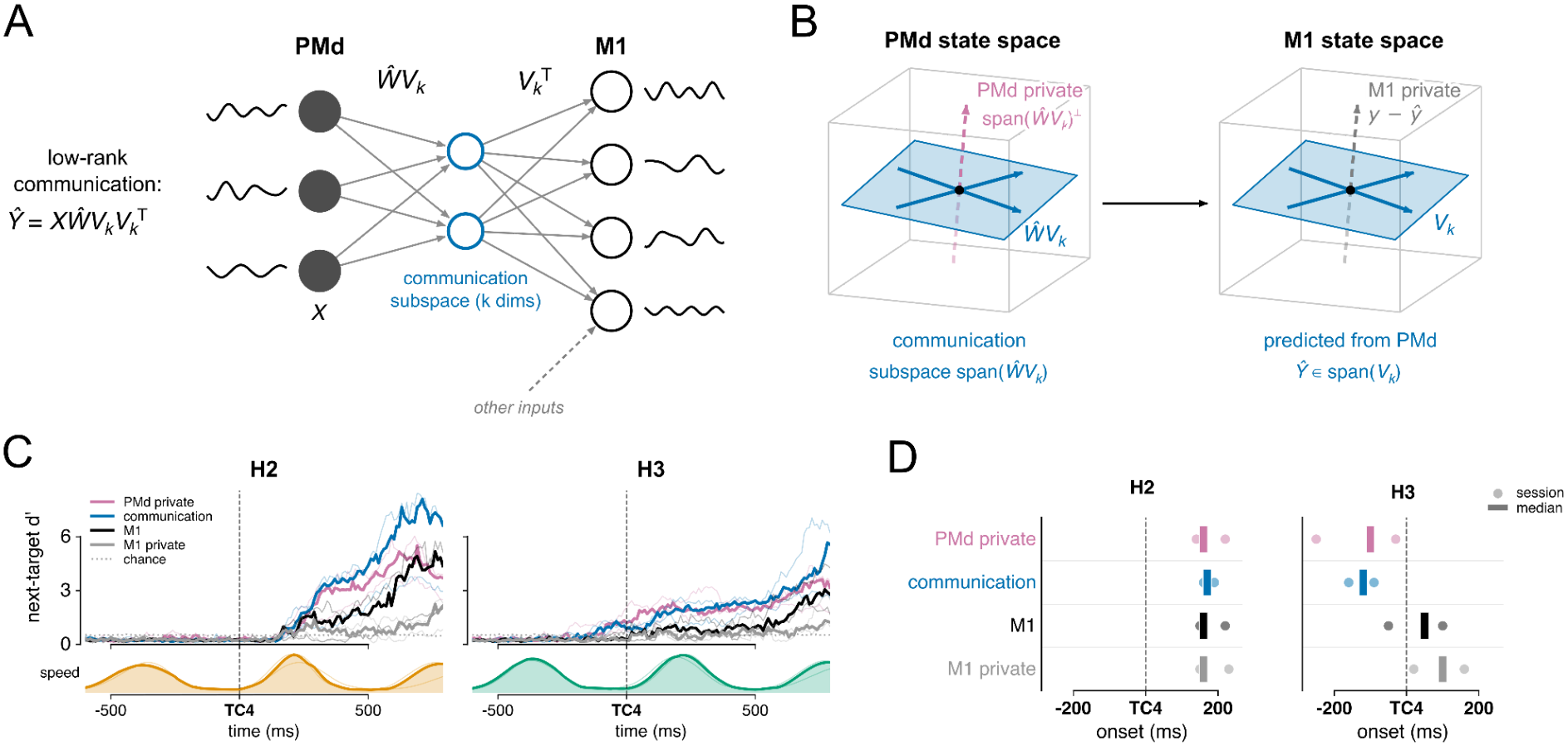
**A)** Low-rank model of communication. M1 activity, Y, is predicted from PMd activity, X, by ridge reduced-rank regression, Ŷ = XWₖ. Here Wₖ = ŴVₖVₖᵀ, where Ŵ is the full-rank ridge solution and Vₖ holds the top k right singular vectors of the fitted values XŴ. The k dimensions of PMd spanned by ŴV□ form PMd’s communication subspace. M1 activity not predicted by PMd is attributed to other inputs. The model was fitted on all trials and horizons without next-target labels. **B)** Geometry of the decomposition. In PMd, the communication subspace, span(ŴV□), is separated from the private subspace, its orthogonal complement, which holds activity that does not predict M1. In M1, activity splits into the part predicted from PMd, Ŷ, which lies in span(Vₖ), and the private residual, Y − XWₖ. For a fair comparison, PMd private was represented by the k highest-variance dimensions of the private subspace, the same dimensionality as the communication subspace. **C)** Next-target d′ over time, aligned on TC4, decoded from PMd private, the communication subspace, all of M1 and M1 private, in H2 (left) and H3 (right). Monkey P, 3 sessions recorded simultaneously in PMd and M1. Thick lines are medians over sessions and thin lines are single sessions. The dotted line is the 95th percentile of the label-permutation null. Bottom: hand speed. **D)** Next-target onset for each representation in H2 and H3. Points are sessions, grey lines connect the representations of one session, and black bars are medians. The dashed line marks TC4.

**Supplementary Figure 4.**
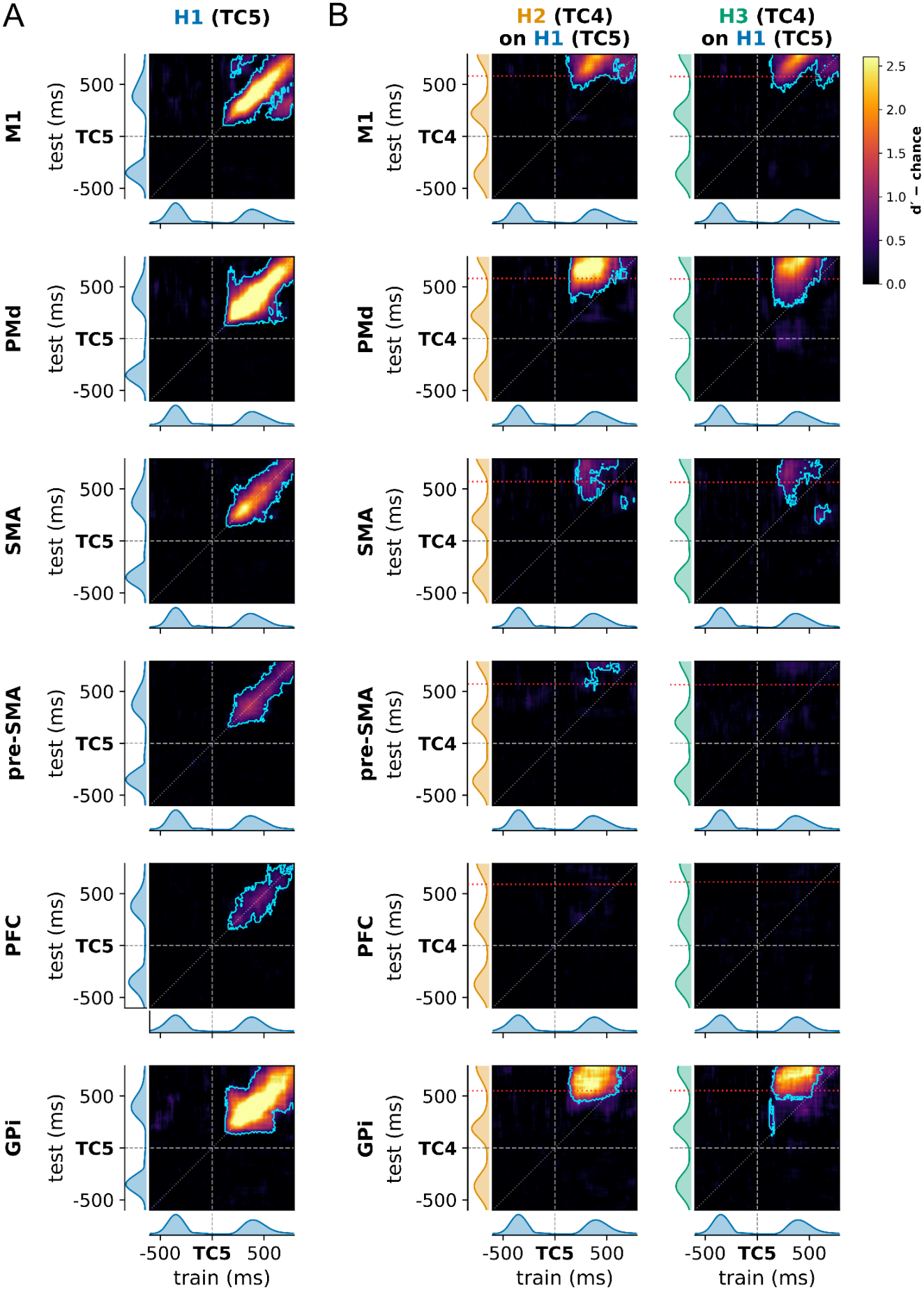
H1 decoding and H2 and H3 activity on the H1 axes in Monkey P. As Fig. 4C and D, for Monkey P and all six areas: M1, PMd, SMA, pre-SMA, PFC and GPi (rows). Sessions: n = 4 per area, except GPi, n = 3.

**Supplementary Figure 5.**
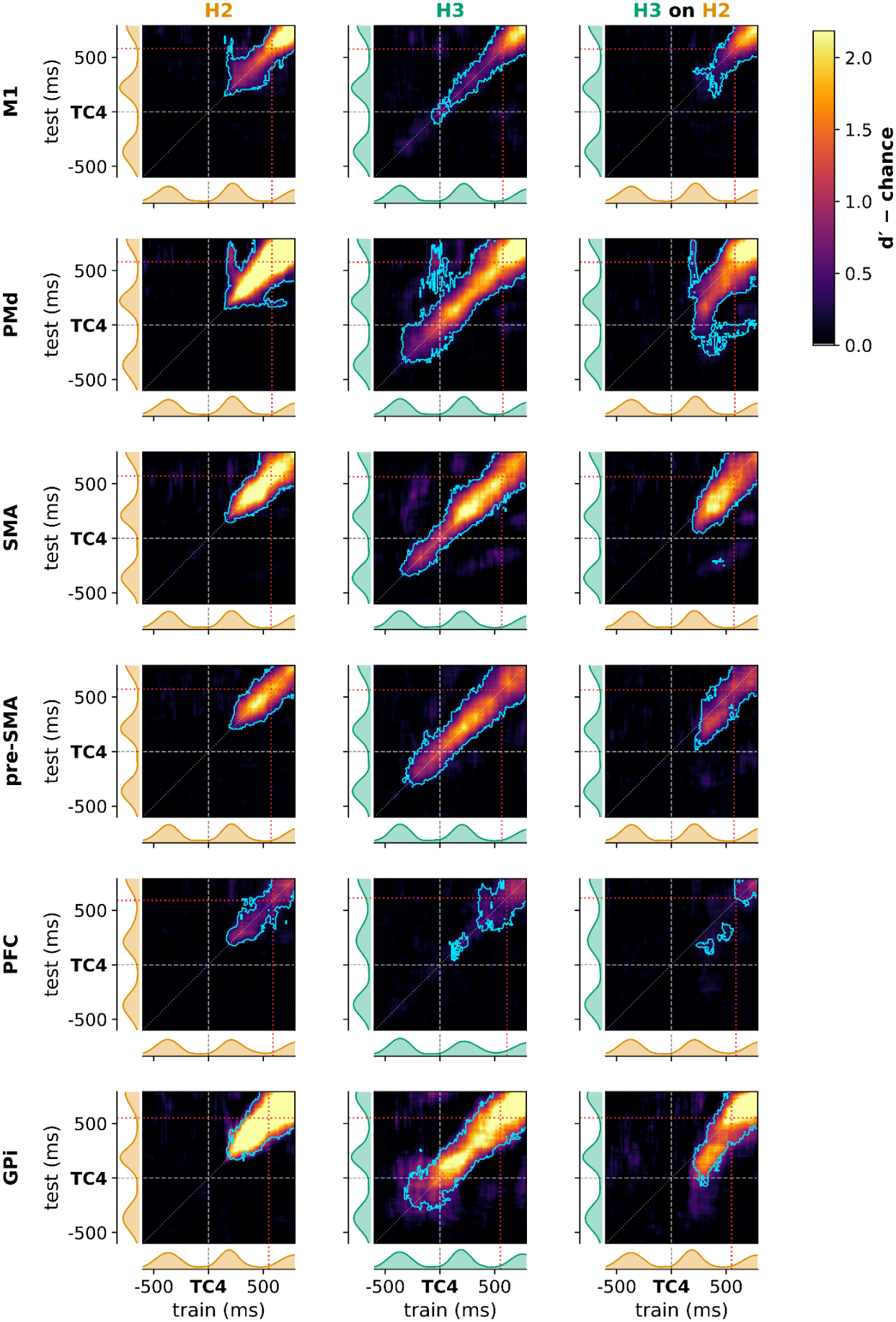
Within-horizon decoding and H3 activity on the H2 axes in Monkey P. As Fig. 4E, for Monkey P and all six areas: M1, PMd, SMA, pre-SMA, PFC and GPi (rows). Sessions as in Supplementary Fig. 4.

**Supplementary Figure 6.**
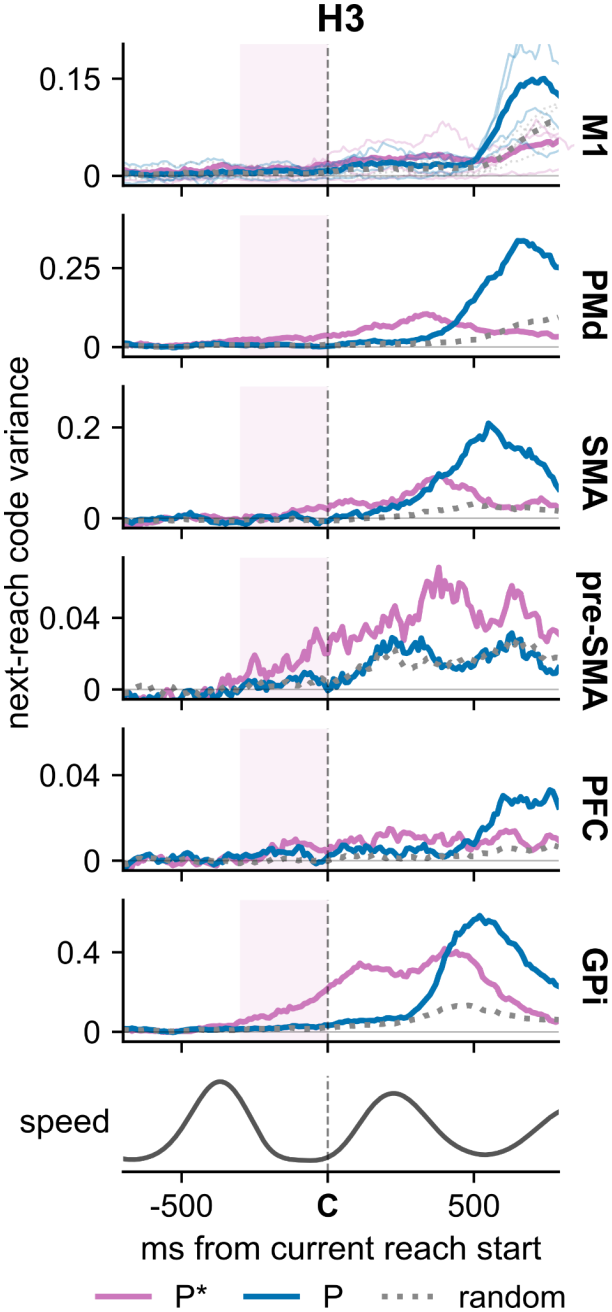
In random sequences, the next reach is encoded first in P* and then in **P.** H3 trials from the random sessions of Monkey P, with reaches 2–6 pooled. Time is aligned on the start of the current reach (C), the end of the hold on the previous target. The next target appeared about 600 ms before this time. Rows, from top: M1, PMd, SMA, pre-SMA, PFC and GPi, then hand speed. Curves show the cross-validated variance of the next-reach code within P* (pink), within P (blue), and within covariance-matched random subspaces (dotted grey; Elsayed et al. 2016). The next-reach code is the set of effects of the next reach’s direction, estimated by regression while controlling for start and end location and for the previous and current reach directions. Its variance within a subspace was computed from independent halves of the trials, so that noise does not contribute, and averaged over 50 random splits. P* is the top five dimensions of the H3 next-reach code in the 300 ms before the current reach began (shaded pink). P is the top five dimensions of the code for the direction of reach 1 during the instructed delay in H1, from 200 ms before to 100 ms after the go cue. The dashed line marks the start of the current reach. Bold lines are means over sessions and thin lines are single sessions (M1: 4 sessions; each other area: 1 session).

**Supplementary Figure 7.**
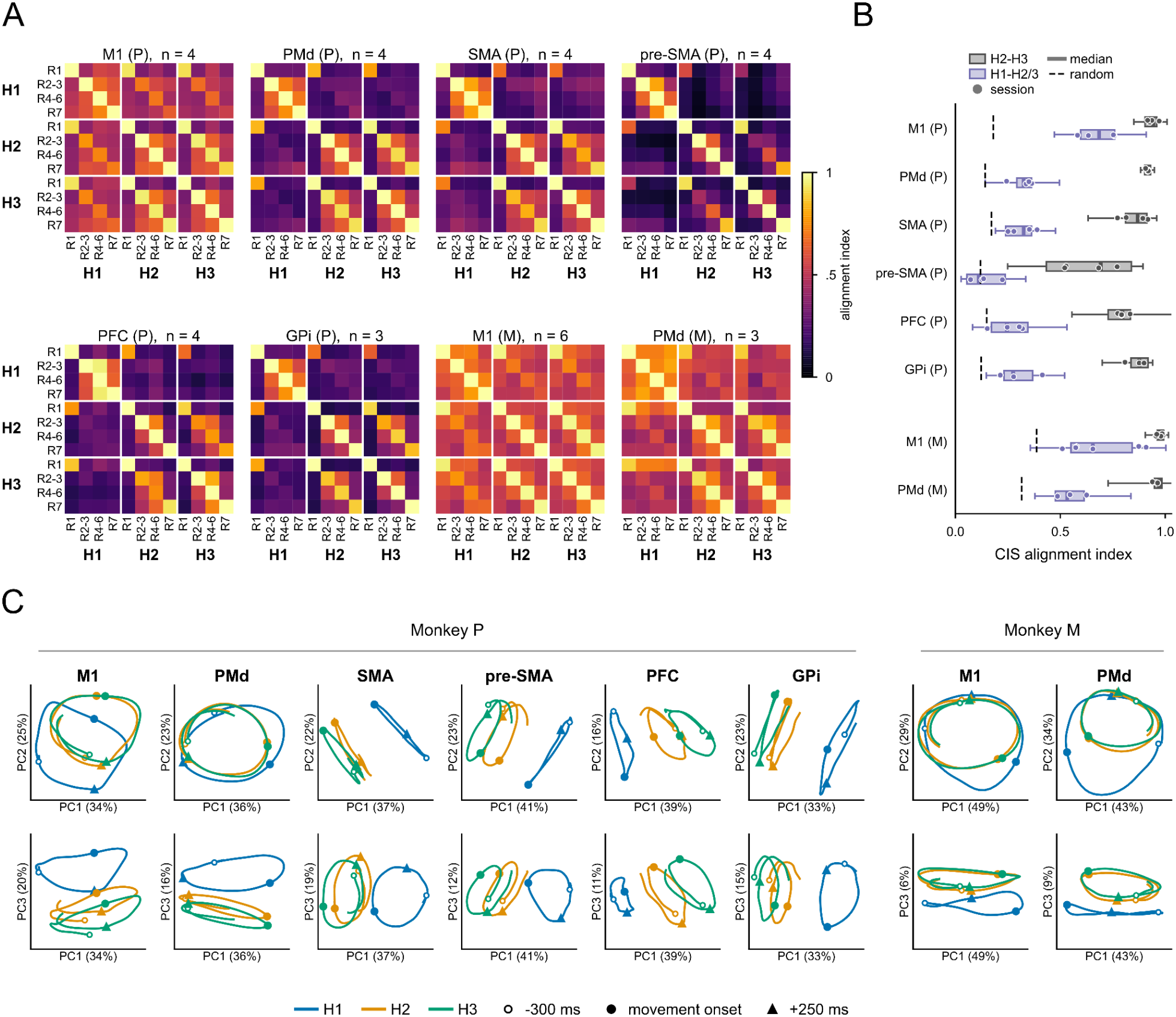
The CIS results replicate in the Segment sessions of both monkeys. **A)** Pairwise CIS alignment between reach groups (R1; R2–3; R4–6; R7) in each horizon, for every area recorded in Monkey P (P) and Monkey M (M); n is the number of sessions. In the Segment sessions, reaches 4–6 had only one or two directions, so the CIS of each group was computed over all reach and direction conditions of its reaches. Rows are data and columns are CIS axes, as in Fig. 5B. Values are means over sessions. **B)** CIS alignment index per area and monkey for the same reach group (R2–3, R4–6 or R7) in two horizons: H2 against H3 (grey) and H1 against H2 or H3 (purple). Boxes show the quartiles over reach-group pairs pooled over sessions, the line inside each box marks the median, and whiskers show the full range. Dots are session means and dashed lines mark the random floor. **C)** Reach- and condition-averaged population state of each horizon in the Segment sessions, as in Fig. 5D, for Monkey P (left) and Monkey M (right). One session per area is shown, the one with the most units.

**Supplementary Figure 8.**
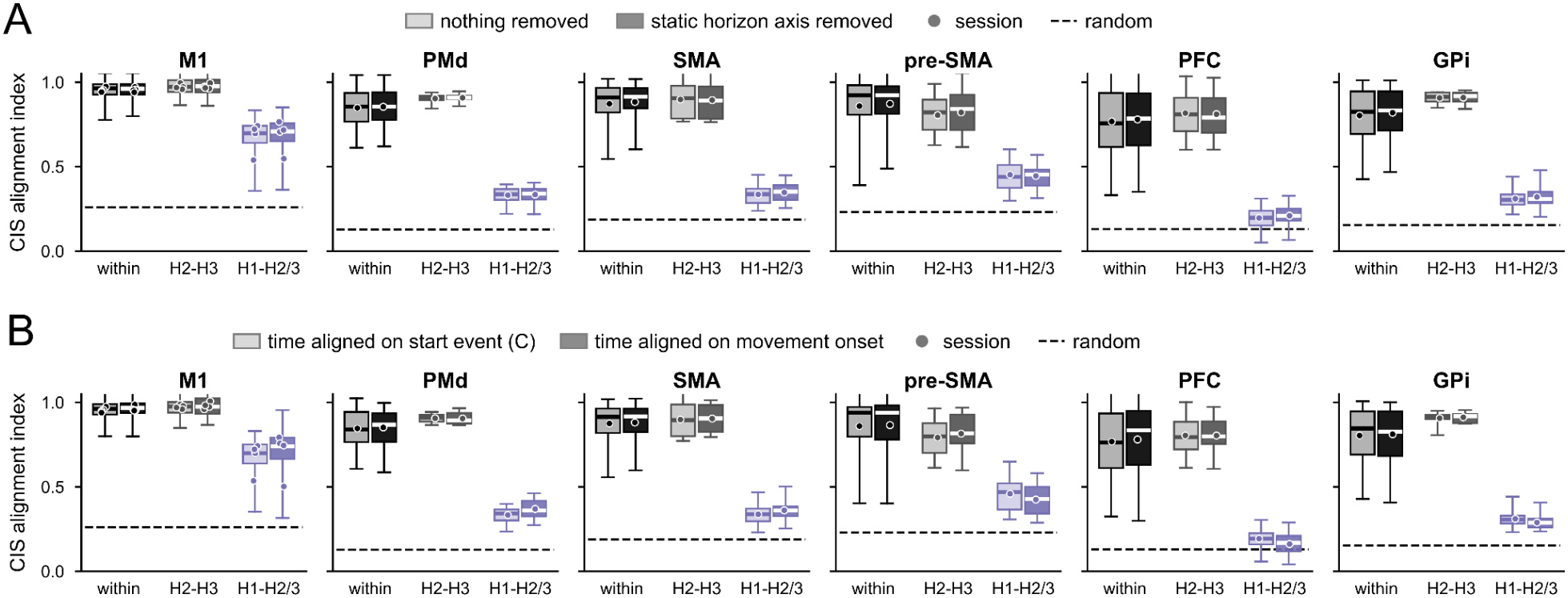
The CIS misalignment between H1 and H2/H3 is not explained by movement timing or by a constant offset between horizons. Random sessions of Monkey P, as in Fig. 5. CIS alignment index by area and pair type for Reaches 2–7: different reaches within the same horizon (“within”), the same reach in H2 and H3, and the same reach in H1 and in H2 or H3. **A)** Nothing removed (light boxes) or the static horizon axis projected out (dark boxes). The static horizon axis comprises the dimensions spanned by each horizon’s time-averaged offset from the mean over horizons, estimated from Reaches 2–7 on the same trials as the CIS axes (at most two dimensions with three horizons). Boxes show the quartiles over reach pairs pooled over sessions, the line inside each box marks the median, and whiskers show the full range. Dots are session means. Dashed lines mark the random floor of the start-aligned analysis. **B)** Each reach aligned on its start event, the go cue or the end of the hold on the previous target (light boxes, as in Fig. 5C), or on its own movement onset, from −300 to +500 ms (dark boxes). Movement onset is the last time before the reach’s peak speed at which hand speed was below 20% of that peak (see Methods).

**Supplementary Figure 9.**
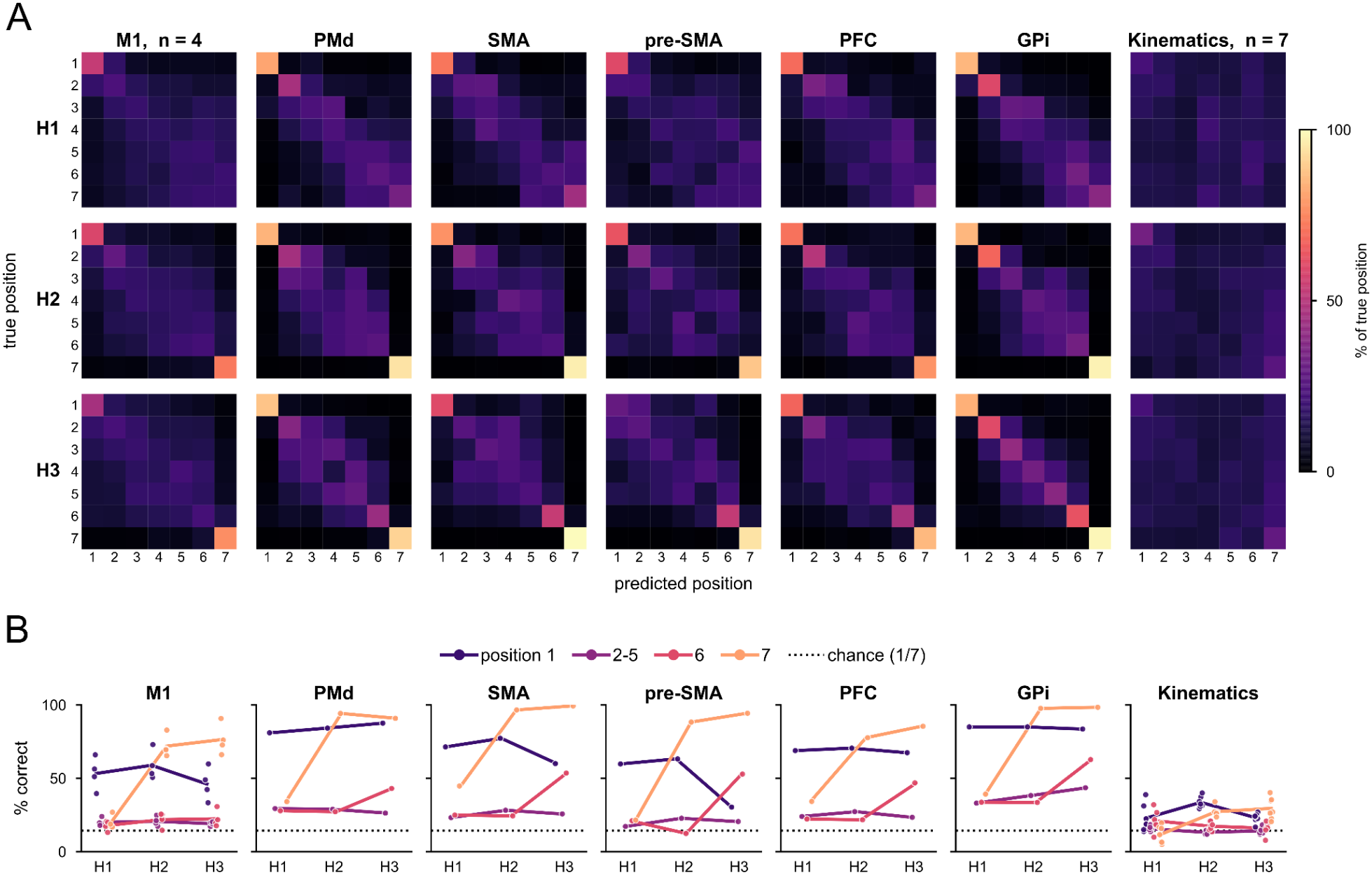
Ordinal position in the sequence is decodable from population activity. Random sessions of Monkey P (M1: 4 sessions; PMd, SMA, pre-SMA, PFC and GPi: 1 session each). Random sessions were used because, unlike in Segment sessions, no position had a fixed target or reach. Each of the seven holds of a trial was labelled with its position in the sequence (1–7). Position was decoded from population activity during the 300 ms hold, while the hand rested on the captured target; position 1 is the hold on the first target, after the first reach. In H2 and H3, the last holds also differed on screen: no upcoming target was visible during the hold on target 7, and in H3 only one upcoming target, instead of two, was visible during the hold on target 6. To remove position information carried by residual hand movement, each neural feature was regressed on hand position, velocity and speed in all five bins, and the fitted part was subtracted; the regression was fitted on training trials only. Position was decoded with shrinkage LDA in 5-fold cross-validation, with all holds of a trial in the same fold, repeated 5 times. Kinematics (last column): the same decoder applied to the hand kinematics alone (position, velocity and speed in the five bins), in all 7 random sessions. **A)** Confusion matrices for each area (columns) and horizon (rows). Each row gives the percentage of holds at one true position that were assigned to each predicted position, so each row sums to 100%. Values are means over sessions; n is the number of sessions where it is more than one. **B)** Percentage of holds decoded correctly at position 1, at the middle positions (2–5, averaged), at position 6 and at position 7, for each horizon. Lines are means over sessions and dots are single sessions, visible only for M1 and Kinematics. Dotted line: chance (1/7). In every session, area and horizon, the overall accuracy of each neural decoder exceeded a null in which position labels were shuffled among the holds of each trial (50 shuffles; p = 0.02, the smallest attainable). The Kinematics decoder reached 14–20% (chance 14%).

